# High-Throughput, Semi-Automated Evaluation of Interstitial Fibrosis in Cardiac Histological Sections

**DOI:** 10.64898/2026.11.29.770084

**Authors:** Abuzar Mahmood, Danyal Ali, Kiet A. Duong, Alex Mansour, Lakshmi Pulakat

## Abstract

Interstitial fibrosis (IF) is a sensitive marker of disease progression and deterioration in cardiac dysfunction. However, standard manual measurement of IF is semi-quantitative, non-reproducible, low-throughput, and prone to user bias—primarily due to the difficulty of manually separating interstitial from other forms such as perivascular, endocardial, and pericardial fibrosis. Modern machine learning methods have successfully automated histological processing for tasks such as cancer detection and assessment of nephropathology, achieving speed, accuracy, and reproducibility that match or exceed human experts. Here, we present an open-source, end-to-end image processing workflow for quantifying interstitial fibrosis in Masson’s Trichrome-stained cardiac tissue. At its core, a fine-tuned Mask R-CNN automatically segments blood vessels to exclude perivascular collagen prior to quantification. Rather than a black box that maps an image directly to a fibrosis score, the pipeline exposes each intermediate step – tissue mask, ROI placement, vessel segmentation, and the thresholded fibrosis mask – as an image a pathologist can inspect, allowing every reported measurement to remain visually verifiable and retain explainable provenance. We demonstrate that our vessel segmentation model performs on par with expert manual labeling—achieving a median Dice coefficient of 0.75 over images with a correctly detected vessels (0.69 on held-out validation images, mean over three training seeds) and a median pixel-wise prediction accuracy of 0.98 - and the full pipeline allows processing significantly larger tissue areas (3x more) in less time (10x reduction in wall time, and 20x reduction in user time) on standard hardware compared to human annotators. To enable further improvements and community benchmarking, we make our full pipeline and labeled training dataset publicly available.

## Introduction

Tissue inhomogeneity presents a significant challenge to automated histological analysis. Variability in histological tissue is derived not only from the biological variability of the specimens obtained, but is also introduced through experimental steps such as sectioning and staining. This significant diversity, compounded by the morphological complexity of the underlying tissue itself has posed significant challenges for automation of histological analysis workflows and has therefore almost exclusively relied on annotation by the experimenter. This manual “analysis” step has repeatedly been shown to be subjective (dependent on the user’s experience and level of skill), slow due to the involved nature of the process, and semi-quantitative at best [1]–[3]. Collectively, these barriers pose significant challenges for research and clinical analyses.

An important example of a clinically-relevant histological feature is cardiac interstitial fibrosis (IF), also known as reactive fibrosis, which reflects fibrous tissue deposition occurring in the heart specifically in response to pathological stimuli such as increased stretch, pressure or volume overload, and neurohumoral activation [4]. This fibrosis thickens collagen septa around and between cardiomyocytes (perimysial and endomysial fibrosis) and impairs cardiac function by reducing electrical conduction across the cardiac tissue and increased mechanical stiffness, as well as being closely linked with processes such as myocyte hypertrophy, fibroblast activation, and extracellular matrix remodeling. Studies in animal models have shown that increased interstitial fibrosis correlates with diastolic dysfunction and adverse outcomes more sensitively than total fibrosis burden [5], [6]. Hence, quantification of interstitial fibrosis offers a sensitive and functionally relevant marker for disease states affecting myocardial compliance and conduction. However, in contrast with whole heart fibrosis, measurement of which focuses on larger infarct scars or replacement fibrosis, IF is difficult to detect by gross whole heart measures since it involves microscopic collagen septa rather than large scar areas.

Despite the importance of this clinical and biomedical research marker, measurement of IF remains a laborious and (at best) semi-quantitative process, requiring manual annotation by the user (clinician or researcher). This is similar to many other standard histological analyses which attempt to quantify histological features by relying on segmentation of the tissue or marking of “regions-of-interest” as a necessary step to focus analysis on relevant sections. In the case of IF, this ROI annotation is further confounded by the need to remove perivascular fibrosis which involves different signaling mechanisms [4] but also tends to “wash-out” IF if included in a selected ROI (see Fig. 1C,D). However, IF quantification is not alone as an important histological feature which requires significant manual effort to quantify; other examples of analyses involving similar ROI marking include quantification of vasculature in tissue [7], analysis of renal tubule morphology to assess nephropathy [8], and quantification of specific cell types such as cancer or immune cells to assess infiltration [9]. Such manual annotation is necessitated by the characteristically high inhomogeneity and complexity of biomedical images and requires significant effort from a trained experimentalist [10]. Further, inter- and intra-plane artifacts and inconsistencies may be introduced into the acquired image as a result of the imaging procedure and methodology, such as variable lighting and stain color [11]. Collectively, these challenges have prevented high-throughput computational processing of histological workloads leaving pathologists and researchers to rely heavily on manual annotation [11].

**Figure 1.**
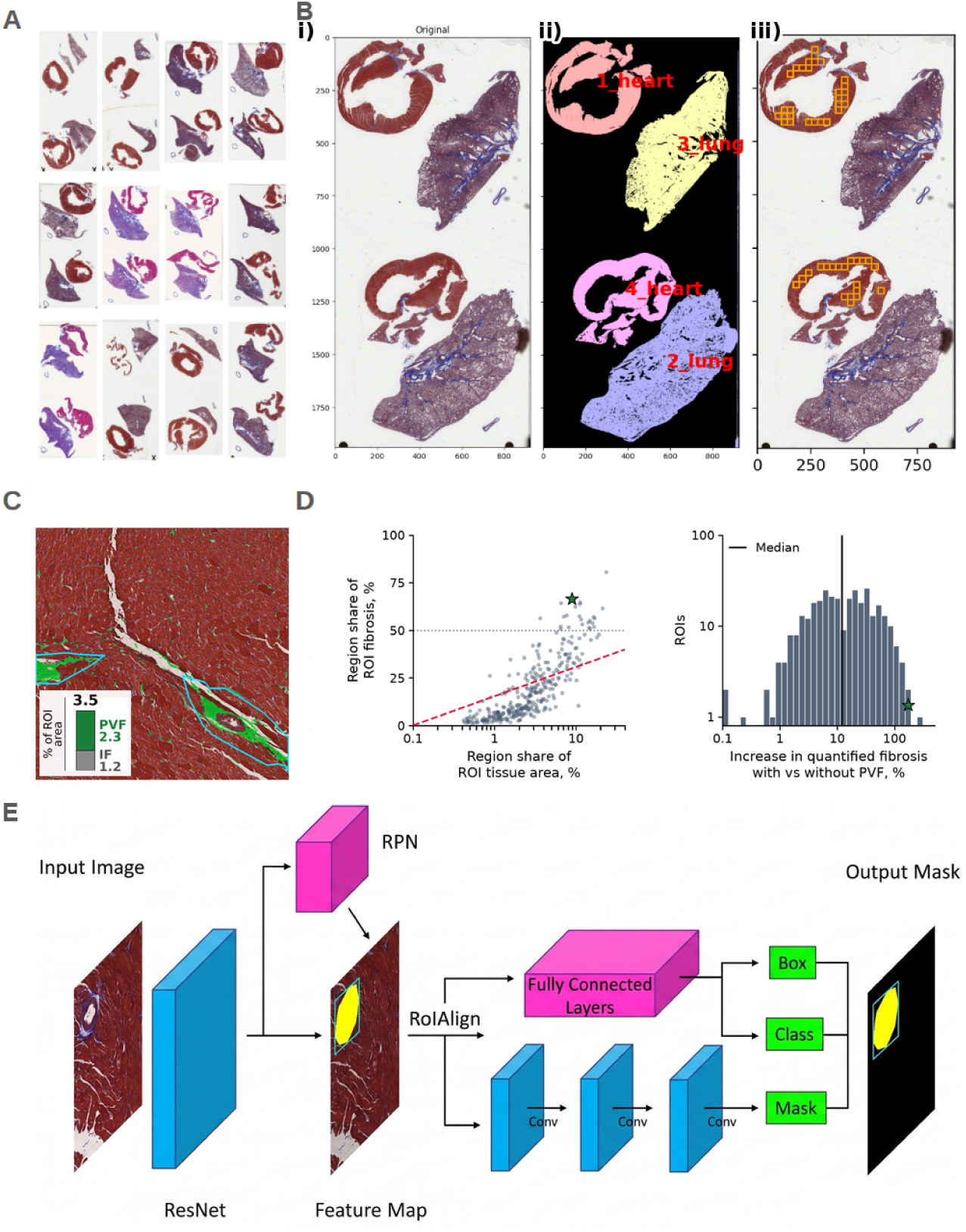
Overview of data structure and processing pipeline. **A)** A collage of 12 slides from the same batch of tissues. Variability in tissue shape and placement highlights the challenge of accurate placement of regions-of-interest for fibrosis quantification. **B)** Steps of image-processing. **i)** Original stained slide, **ii)** Slide after performing intensity thresholding, morphological operations, and labeling of tissues, **iii)** Placement of regions-of-interest on heart tissues. **C)** Colorimetric detection of fibrosis in Masson’s trichrome stained cardiac tissue, demonstrating the “wash-out” of IF quantification if a blood vessel is included in an ROI. Detected fibrosis is overlaid in green, and the expert-annotated perivascular region is outlined in cyan. Inset) Where the fibrosis measured over the entire ROI comes from: the ROI’s total fibrotic area (vessel included), as a percentage of its tissue area, stacked into the part lying inside the annotated perivascular region (PVF) and the part outside it (IF). **D)** PVF is pervasive, disproportionate to its area, and inflates the IF measurement when a vessel is included in an ROI (322 vessel-containing ROIs; star, the ROI in C). Left, the region’s share of the ROI’s fibrosis against its share of the ROI’s tissue area (log x-axis; dashed, equal share; dotted, half of the fibrosis): a median 13.7% of the fibrosis (IQR 6.5-27.9%) from 2.7% of the area (IQR 1.3-4.8%); above equal share in 321 of 322 ROIs (median 4.8-fold) and over half of the fibrosis in 24. Right, histogram (log-log) of the increase in quantified fibrosis with the vessel left in the ROI versus excluded (solid, median; changes below 0.1% pooled in the first bin): median +12% (IQR +5 to +33%), higher in 321 of 322 ROIs, above +50% in 48 and above +100% in 12 (maximum +294%). **E)** Mask-RCNN structure used for machine-labeling of blood-vessels. Adapted from [24]

Modern workflows are attempting a “Move from Traditional Histopathology to Digital” processing and analyses [12]–[14] by developing “AI applications in histopathology” [13]–[15] precisely to overcome these challenges of manual, subjective analysis [14], [16], [17]. In addition, the time-intensivity of this process results in only small sections of the stained tissues being analyzed, leading to incomplete and biased results. For such reasons, manual annotation is not feasible for large datasets. Robust and automated segmentation methods that can overcome the inherent challenges of biomedical image segmentation therefore represnt a critical need, especially for applications conventionally relying on a manual approach.

To address this gap, we have developed autoIF, an end-to-end pipeline that combines computer vision with deep learning to identify tissues, detect vessels, and quantify interstitial fibrosis in a high-throughput fashion while closely tracking expert annotation. The autoIF pipeline includes modules for tissue segmentation, smart region selection, advanced vessel detection, and fibrosis quantification, all within a reproducible workflow framework. The autoIF pipeline addresses these challenges through a multi-stage approach that includes: 1) initial annotation through intelligent thresholding and region identification, 2) final annotation with precise tissue labeling and mask generation, 3) region suggestion for strategic selection of analysis-ready sections, 4) vessel detection using deep learning-based identification of vascular structures, and 5) quantification of interstitial fibrosis (see Fig. 1).

The biological variability and complexity of vessel detection is handled by the use of a mask R-CNN, a variant of convolutional neural networks (CNNs) which effectively map highly complex relationships between the input image (ROI) and desired output (mask or label for blood vessels) through interconnected stacks of nonlinear functions. Contrary to alternative supervised learning approaches such as support vector machines, there is no manual hand-crafting or fine-tuning of features in the input, which allows these networks to learn arbitrarily complex functions (see Supp. Fig. 2 for filter analysis of the trained network). CNNs can therefore achieve impressive performance and directly handle complex data without manual engingeering of data features [18]. Additionally, such a CNN-based approach is fully automated and trained models are reusable after establishment [19], contributing to robustness and reproducibility of analyses. Indeed, deep learning approaches have matched or exceeded expert-level performance in analogous histopathology tasks such as cancer detection [20] and nephropathology assessment [21].

We show that the vessel segmentation of our pipeline is on par with expert labelers, that its fibrosis scores correlate strongly with expert manual quantification, and that it significantly reduces both total workflow time and user time, while increasing the tissue area analyzed multifold. The computationally expensive vessel detection step can be arbitrarily sped up by parallel deployment to process larger workloads in a high-throughput manner, although we show that it works well on standard commercial machines. Importantly, our proposed pipeline can potentially be extended to other similar segmentation tasks to facilitate understanding of other diseases and to aid targeted clinical treatment. Two properties of the pipeline are worth emphasizing at the outset, as they distinguish it from end-to-end deep-learning solutions that map a slide directly to a score. First, it is open-source and modifiable, so it can be inspected and adapted rather than retrained as an opaque unit. Second, it is decomposed into discrete stages whose intermediate outputs are themselves images – the tissue mask, the placed ROIs, the predicted vessel masks, and the thresholded fibrosis mask – each of which a pathologist can check by eye. Quantification therefore remains visually verifiable and explainable at every step, rather than resting on a single unauditable inference. We make our source code freely available online at https://github.com/pulakatlab/autoIF and the annotated training dataset and trained model weights are available on Zenodo and HuggingFace Hub repositories respectively (see Methods for access information), for further development by the community.

### Comparison with Existing Literature

Several computational tools have been developed for cardiac tissue analysis. Gratz et al. developed tools for automated histological image analysis and quantification in cardiac tissue, though focused on gross (whole heart) quantification without detailed classification-specific metrics [22]. JavaCyte [2] provides an open-source tool for automated quantification of key hallmarks of cardiac structural remodeling, resolving overall and endomysial fibrosis alongside capillary density and size; its fibrosis compartments are however defined relative to cardiomyocytes rather than to vessels, so perivascular collagen is not separated out. Other CNN-based approaches have focused on direct pixel-wise segmentation of fibrosis, myocytes, and background [23]. However, these existing tools have limitations in terms of vessel-specific segmentation accuracy and adaptability, and do not explicitly isolate perivascular from interstitial fibrosis (see Fig. 1C,D). This omission is critical, as perivascular collagen can confound measurements of true interstitial fibrosis, which is a more sensitive marker of diffuse pathology.

## Results

IF has continued to be quantified using experimenter-annotated ROI-based methodologies which has precluded a robust, high-throughput measurement of IF. Here we demonstrate that autoIF, a semi-automated image processing pipeline based on a mask R-CNN to remove blood vessels (and their corresponding perivascular fibrosis), yields fibrosis scores that correlate strongly with expert quantifications, while both significantly increasing the area of tissue analyzed (hence providing a more granular measurement of the tissue) as well as reducing workflow-time by 10x and user-time by 20x on a standard commercial machine.

### Overview of Pipeline

An overview of the workflow / pipeline is given in Fig. 1. To handle the variability in bulk tissue morphology and sectioning across histology slides (Fig. 1A), we begin by extracting the mask for the cardiac tissue under consideration by adaptive thresholding (Otsu’s Method). Tissues are labeled by the user, and oversegmentation is corrected by the user applying the same labels to multiple segments (Fig. 1Bii). We note that his is the only obligate manual step in the pipeline. Once the tissue mask is determined, given user-specified parameters for boundary exclusion length (to avoid peri- and endo-cardial fibrosis), window size, and stride, ROIs are delineated on the tissue of interest (Fig. 1Biii). Once ROIs are specified, perivascular fibrosis must be excluded to allow calculation of IF, since perivascular collagen otherwise “washes out” the IF measurement for any ROI containing a vessel (Fig. 1C,D); this is done using a robustly-trained mask R-CNN.

The mask R-CNN (Fig. 1D) takes the ROI sections as inputs and returns, for each detected vessel, a confidence score and a heatmap of mask probabilities for the pixels belonging to it. Instances above a score threshold are binarized (at a mask probability of 0.5) and combined into a single vessel mask for removal of blood vessels from the ROI (see Methods). Following exclusion of blood vessels (and their contained perivascular fibrosis), IF is calculated by color thresholding (Fig. 1C).

Our primary contributions are generating an end-to-end whole-slide image processing pipeline that segments vessels on par with expert annotators and yields fibrosis scores strongly correlated with manual quantification, made possible by finetuning a pre-trained mask R-CNN (see Methods) to allow blood vessel detection and removal from quantification in Masson’s Trichrome-stained cardiac sections. We begin by describing the process for generation of the training set for the mask R-CNN and validation of annotation by experts.

### Generation and benchmarking of labeled dataset

#### Statistics of Labels per Training Image

A total of 534 non-overlapping ROI-images were extracted from 21 tissue sections from 13 slides (the location of 524 of the 534 labeled ROIs is shown in Supplemental Figure 6). The distribution of labels per image in the training dataset exhibited considerable variability, reflecting the natural heterogeneity of vascular density across cardiac tissue sections. The training dataset comprised images with varying vessel content to ensure robust model generalization (Fig. 2A). Of the selected ROIs, 63.9% (341 positive images) were labeled as containing vessels, and 36.1% (193 negative images) had no labeled vessels (Fig. 2A inset). This balanced representation is critical for training the network to accurately distinguish vessel-containing regions from vessel-free tissue, reducing false positive predictions. The inclusion of negative samples helps the model learn the full spectrum of tissue appearances and prevents overfitting to vessel-only features.

**Figure 2.**
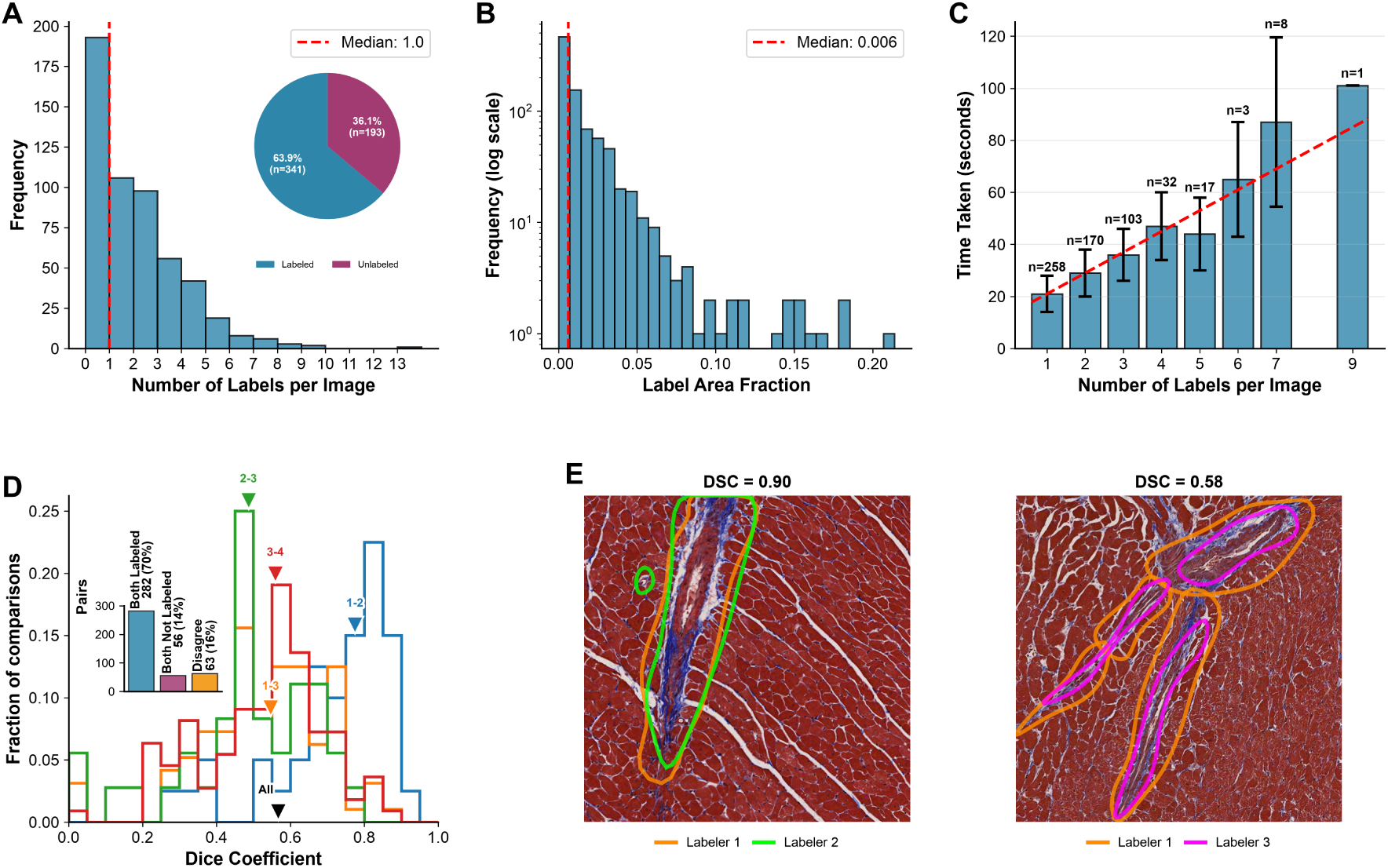
Properties of training dataset. **A)** Distribution of labels per image across all 534 images (the zero bin holds the 193 images with no labels). A single label may contain multiple blood vessels if the vessels were adjacent. Inset) Pie-chart showing fraction of images with and without labels. **B)** Fraction of image area occupied by each label (log-scaled frequency). **C)** Time taken to label images with different numbers of labels, pooled over all four annotators (bars: median, error bars: median absolute deviation). The dashed red line is a median regression of per-label time on the number of labels (8.0 s per additional label, 95% bootstrap CI 6.3-9.8 s; R^2^ = 0.94 with respect to the plotted medians). **D)** Inter-rater reliability measured using the Dice coefficient for every (image, annotator-pair) comparison in which both annotators labeled at least one vessel (n=282 comparisons from 303 images labeled by more than one annotator; see text). Step histograms of the four annotator pairs are overlaid (each normalized to the fraction of that pair’s comparisons); the triangle on each histogram marks that pair’s median and the black triangle on the x-axis marks the median over all pairs (0.57). Pairs are labeled by the annotators’ numbers (the same numbers are used in panel E and Supplemental Table 1). Inset) Presence/absence of labeling in all 401 (image, annotator-pair) comparisons: both annotators labeled the image (282), neither labeled it (56), or they disagreed (63). **E)** Representative images visualizing similarity in labels across 2 labelers (two different annotator pairs). Labels for each labeler are indicated using different colored contours.

The number of labeled vessels per image followed an exponential-like distribution, with a range of 0-13 labels per image (1-13 among the 341 vessel-positive images) and a median of 1 labeled vessel per image over all images (2 among positive images; Fig. 2A), however, single labels potentially encompassed multiple adjacent blood vessels. This distribution pattern is consistent with the anatomical organization of cardiac vasculature, where vessel density varies by tissue region and section depth [25]. The area fraction occupied by individual labels also followed an exponential-like distribution with a median of 0.006 (or approximately 0.6% of image area; Fig. 2B). The generally low figure for label area coverage highlights the challenge of detecting relatively sparse vascular structures within larger tissue sections. However, note that for 5.7% of labels, >=5% of the image area was labeled as vasculature. Fig. 2C shows time taken for labeling against the number of vessels labeled per image, pooled over all four annotators. This analysis provides important context for time taken to perform this task. The median labeling time per labeled image was 17-31 seconds across the four annotators, and rose from a median of 21 seconds for images with one label to 47 seconds for images with four labels (a straight-line median regression gave 8.0 seconds per additional label, 95% CI 6.3-9.8; it explains 94% of the variance of the binned medians), demonstrating the labor-intensive nature of manual annotation and underscoring the value of automated approaches for large-scale studies.

#### Inter-User Reliability

To assess the consistency and reliability of manual expert annotations, we evaluated inter-rater agreement between independent labelers using the Dice similarity coefficient (DSC). Four annotators contributed labels, and 303 of the 534 images were labeled by two or three of them, giving 401 (image, annotator-pair) comparisons across four annotator pairs. Across the 282 comparisons in which both annotators labeled at least one vessel, the median DSC was 0.567 (IQR 0.441-0.678; Fig. 2D); as a robustness check that does not weight images by their number of annotator pairs, the median over images of the per-image mean pair DSC was 0.560 (n=220 images). This indicates moderate agreement in vessel boundary delineation, and agreement differed between annotator pairs, with pair medians ranging from 0.487 to 0.775 (Supplemental Table 1). This is in-range of inter-rater reliability values reported for manual annotation by radiologists in other imaging tasks: contouring pancreatic tumors on CT gives a mean DSC of 0.81 among radiation oncologists and 0.69 among radiologists [26], and MRI-based segmentation of liver lesions gives a mean DSC of 0.79 between operators, rising only to 0.85 when the same operator repeats the contour [27]. At the whole-section level (Fig. 2D inset), annotators agreed on whether an image contained a vessel in 338 of 401 comparisons (84.3%): both labeled a vessel in 282 comparisons and neither did in 56. In the remaining 63 comparisons (15.7%) only one of the two annotators labeled a vessel; these were spread across all four pairs, and in the pair of Labelers 3 and 4 27 of the 29 disagreements were images that only Labeler 4 labeled (Supplemental Table 1). Representative images visualizing label similarity across pairs of labelers (Fig. 2E) show that differences primarily occurred at vessel boundaries, reflecting the inherent challenge of precise edge delineation in histological images with variable staining intensity.

Agreement scaled with vessel size: across the 282 both-positive comparisons, mean vessel area was positively associated with inter-labeler Dice (Pearson r = 0.477, Spearman r = 0.513, both p<0.001; Supp. Fig. 1A), and the weighted-least-squares slope was significant (p<0.001), with the spread of that agreement narrowing at larger vessel sizes (Breusch-Pagan test for heteroscedasticity, p=0.016). Consistent with this, the quartile of comparisons with the greatest inter-rater disagreement had smaller mean vessel area (median 7,376 px^2^, N=71) than the most concordant quartile (median 25,754 px^2^, N=71; Supp. Fig. 1B). This means that disagreement in labeling was concentrated in the smallest, least IF-relevant vessels, while larger vessels -those that affect IF quantification the most - were reliably labeled.

### Network Training and Benchmarking

#### Training

To ensure generalization across diverse histological appearances and prevent overfitting, a data augmentation strategy was applied to the training dataset, including spatial transformations (horizontal and vertical flips, 90° and 270° rotations, and shear), color perturbations, and vessel-specific manipulations (vessel removal and artificial-vessel compositing) (see Fig. 3A and Methods). The Mask R-CNN network was trained on a random 80% of the 534 labeled ROI-images (427 images, plus augmented samples) and monitored on the remaining 20% (107 held-out validation images). Fig. 3B shows that the training loss fell steadily over the 90 training epochs, whereas the validation loss was lowest early in training (epoch 8 in the original run; epochs 11-26 in three retrainings with different training seeds) and rose thereafter; the epoch-8 checkpoint of the original run, selected by lowest validation loss, was used for all results below, and the later epochs overfit the training images. Examples of predictions on held-out validation images are shown in Fig. 3C. The next section presents results for quantitative benchmarking of prediction performance.

**Figure 3.**
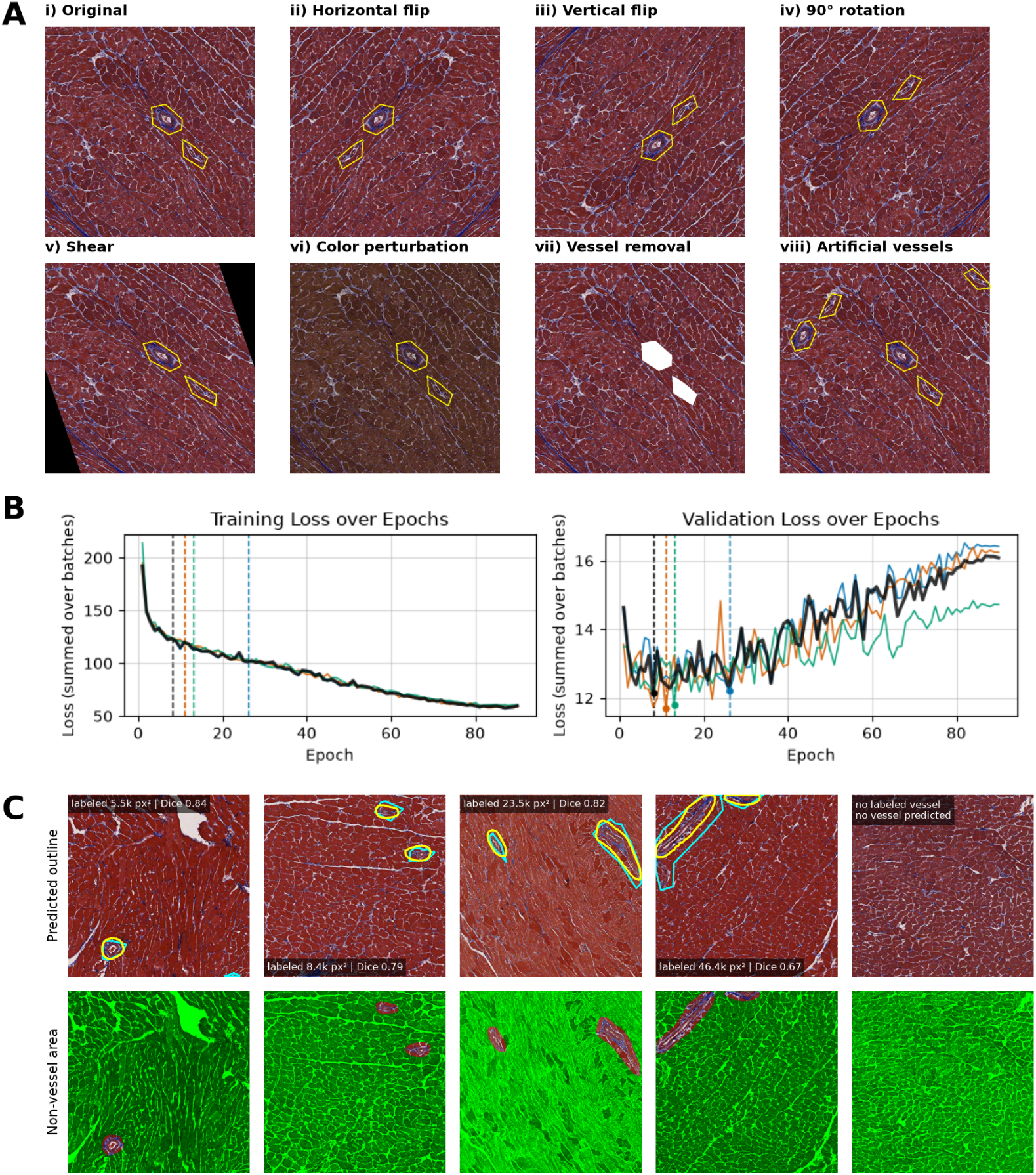
Neural network training. **A)** Augmentation transformations used to increase robustness of network training, each applied to the same labeled ROI (annotation outlined in yellow). **i)** Original image, **ii)** horizontal flip, **iii)** vertical flip, **iv)** 90° rotation, **v)** shear, **vi)** color perturbation, **vii)** removal of vessels (annotated regions filled white, empty mask), **viii)** addition of artificial vessels (a rotated, rescaled and translated copy of the annotated vessels is pasted onto the same ROI). ii-vi are applied on the fly during training (geometric ones with probability 0.5, color perturbation always); vii-viii are pre-generated samples. B) Training (left) and validation (right) loss, each summed over the batches of an epoch (269 training batches and 27 validation batches, so the two curves are on different scales; different colors denote different seeds). Dashed lines mark each run’s epoch of lowest validation loss. C) Predictions of the selected checkpoint on five held-out validation ROIs. Top: expert label (cyan) and predicted outline (yellow; instances with score >0.7), with total labeled area and Dice; bottom: predicted vessel regions in original color, other tissue in green.

### Benchmarking

#### Prediction Accuracy

The Mask R-CNN model was benchmarked on all 534 labeled ROI-images and, separately, on the 107 held-out validation images of the 80/20 split used for training. Because the all-image evaluation includes the 427 training images, it is an optimistic estimate of performance on new images, and the held-out numbers are the more conservative guide. At the coarsest level, that of whether an image contains a vessel at all, the model agreed with the ground-truth annotation on 445 of 534 images (83.3%): of the 341 vessel-containing images it detected a vessel in 273 (80.1%), and of the 193 vessel-free images it correctly returned no detection in 172 (89.1%; the other 21 received a false-positive prediction) (Fig. 4A). Resolving the vessel-containing images further by whether the detection landed in the right place (Fig. 4B), the large majority (269 images, 78.9%) were correctly detected, with a small minority mislocalized (4 images, 1.2%, a predicted region present but not overlapping the true label) or missed entirely (68 images, 19.9%, no predicted region). On the held-out validation images alone (107 images, of which 60 contained a labeled vessel) the reported model (L4 run) detected a vessel in 46 of 60 vessel-containing images (76.7%; none mislocalized, 14 missed) and correctly returned no detection in 40 of 47 vessel-free images (85.1%).

**Figure 4.**
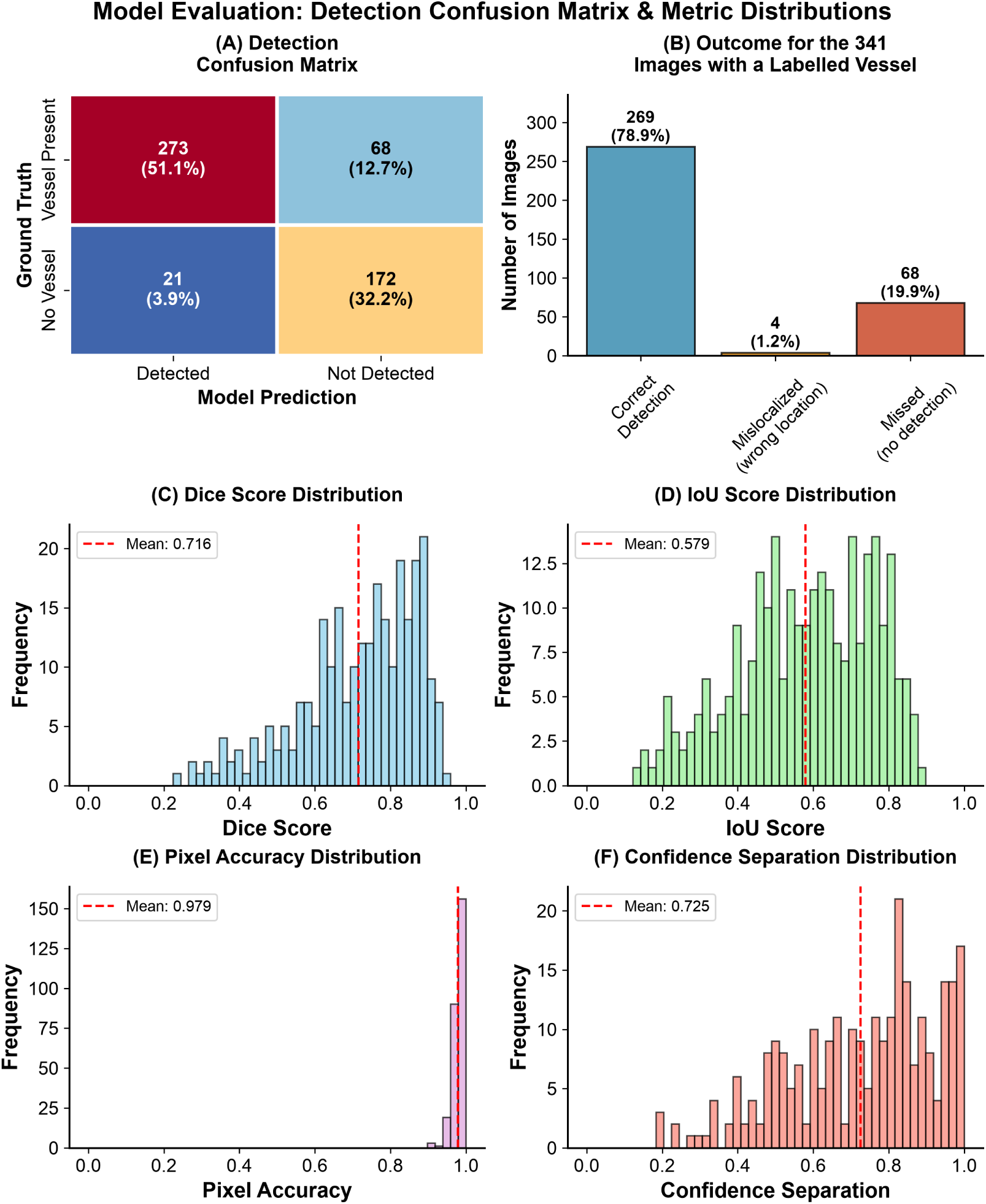
Model prediction accuracy at the image and pixel level, evaluated on all 534 labeled ROI-images (including the 427 training images; held-out validation results are given in the text). **A)** Image-level confusion matrix comparing ground-truth vessel presence against model detection (any predicted vessel region) across all 534 images. **B)** Outcome breakdown for the 341 images containing a labeled vessel, distinguishing correct detections from mislocalized detections (a predicted region is present but does not overlap the true label) and missed detections (no predicted region). **C-F)** Distributions of per-image evaluation metrics across the 269 correctly detected images (the images with non-zero scores; the remaining 265 are vessel-free images, missed vessels or mislocalized detections, see A-B): **C)** Dice similarity coefficient (median 0.75), **D)** Intersection-over-Union (IoU; median 0.60), E) pixel-wise accuracy (median 0.98), and **F)** confidence separation between vessel and background pixels (fraction of labeled vessel pixels covered by the prediction minus fraction of background pixels covered; median 0.77). Dashed red lines indicate the mean value for each metric (0.716, 0.579, 0.979 and 0.725).

Turning to the quality of the boundaries themselves, the metrics below are medians over the 269 images in which a vessel was correctly detected (Fig. 4C-F); for vessel-free images, missed vessels and mislocalized detections the overlap metrics are fixed by the detection outcome above (1 for a correct empty prediction, 0 otherwise) and are excluded. Over these images the model achieved a median Dice similarity coefficient (DSC) of 0.75 (Fig. 4C) and a median intersection over union (IoU) of 0.60 (Fig. 4D), indicating accurate prediction of blood vessel boundaries; IoU is a standard evaluation measure for semantic segmentation tasks and is the more conservative of the two. Median pixel-wise prediction accuracy was 0.98 (Fig. 4E), though as noted in Methods this metric is evaluated over every pixel of the ROI and is therefore dominated by correctly classified background. Confidence separation, which for the binary predicted mask used here is the fraction of labeled vessel pixels covered by the prediction minus the fraction of background pixels covered by it, had a median of 0.77 (Fig. 4F); it is zero by construction for the 193 vessel-free images and the 68 images with no prediction, and negative for the 4 mislocalized cases in which the prediction fell entirely outside the labeled vessel. Counting missed and mislocalized vessels as zero, the median DSC over all 341 vessel-containing images was 0.69 (median IoU 0.52). On the held-out validation images the corresponding medians were lower: DSC 0.69 and IoU 0.52 over the correctly detected images (pixel-wise accuracy 0.97), and DSC 0.61 and IoU 0.44 over all 60 vessel-containing validation images; these are means of the per-seed medians over three training seeds (per-seed ranges: 0.68-0.69 and 0.52-0.53 over the correctly detected images; 0.55-0.65 and 0.38-0.48 over all 60). For comparison, the median DSC between individual expert annotators was 0.57 (Fig. 2D), so the overlap of the model’s predictions with the annotators’ combined labels is comparable to or higher than the overlap between two annotators, whether measured over correctly detected images (0.75), all vessel-containing images (0.69) or held-out vessel-containing images (0.61, mean over three training seeds). This comparison is indicative rather than exact: the model is scored against the union mask of all annotators who labeled an image, a different reference from the single annotator in a pairwise comparison; it was trained on labels from the same annotators; and the all-image figures include the 427 training images. The all-image median DSC (0.75) lies within the 0.69-0.85 range reported for manual inter-observer agreement on comparably difficult radiological structures [26], [27], and the held-out median (0.685, mean over three training seeds) just below it. The all-image value is also of similar magnitude to that of a recent U-Net variant for brain metastasis gross tumor volume on CT (DSC 0.75 [28]), although the tasks differ. The model returned no detection for 89.1% of vessel-free ROIs, though 21 ROIs received a false-positive prediction.

Expectedly, model performance was not uniform across vessel sizes. Plotting per-image IoU and Dice against the fraction of the image occupied by the ground-truth label (the 341 vessel-containing images; Supp. Fig. 2) shows that scores rise steeply with vessel size (Spearman r = 0.55, p < 0.001 for both metrics) around a logistic inflection at about 0.7% of image area and then flatten (fitted plateau: IoU 0.61, Dice 0.74), while nearly all zero-score cases (missed or mislocalized vessels, 72 of 341 images) occur at the smallest annotated areas – 60% of images in the smallest size quintile (41 of 68; 0.15-0.98% of image area) score zero, against 1.4% in the largest (1 of 69). The failure modes above are therefore concentrated on the sparsest, smallest labels rather than distributed across the dataset – the same size dependence seen between human labelers (Supp. Fig. 1), and the least consequential region of the distribution for interstitial fibrosis quantification, since the smallest vessels contribute correspondingly little perivascular collagen.

#### Speed and Computational Efficiency

Inference time for vessel boundary detection varies substantially with the underlying hardware. A systematic single-image (batch size 1) benchmark across seven machines (Fig. 5) found CPU-only inference times of 0.69-3.52 seconds per image, remaining feasible on widely available hardware without requiring specialized GPU infrastructure. However, GPU acceleration reduced inference times to 0.018-0.081 seconds per image (12-56 images/sec) – a 20- to 100-fold speedup over CPU-only processing, depending on the specific hardware compared. This acceleration is particularly valuable for large-scale studies involving hundreds or thousands of tissue sections. The same benchmark shows that throughput scales unevenly with raw hardware specifications as batch size increases: the most modern server-grade GPUs (A100, H100) benefit substantially from batching, while CPU throughput remains comparatively flat (Fig. 5A-B). Raw specifications are likewise an imperfect guide to throughput: comparing each configuration’s allocated vCPUs against its CUDA core count shows that core count alone does not linearly predict inference speed, reflecting the additional contributions of per-call kernel-launch overhead, memory bandwidth, and generation-specific optimizations (Fig. 5C).

**Figure 5.**
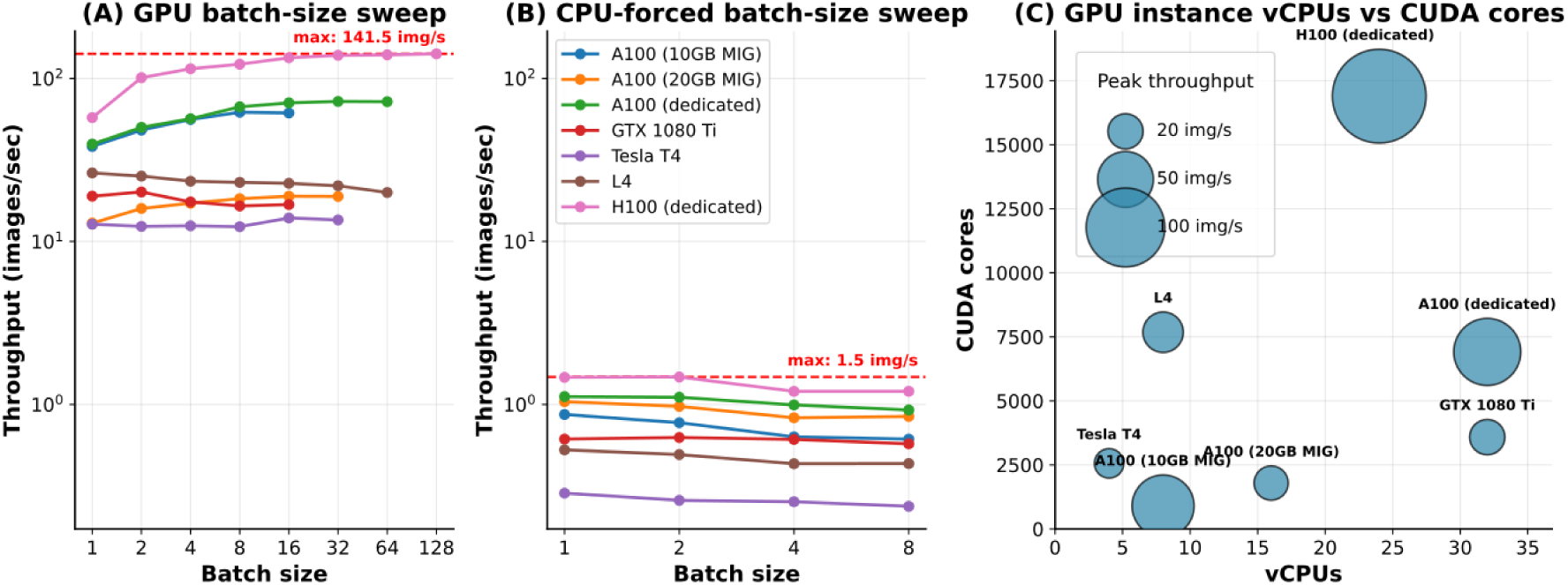
Inference throughput scales unevenly with hardware across GPU and CPU configurations. **A)** Inference throughput (images/sec) as a function of batch size for each of seven GPU configurations, measured on-device. Red dashed line marks the maximum observed throughput (H100, 141.5 img/s). **B)** Throughput vs. batch size for the same configurations with computation forced onto CPU only. Red dashed line marks the maximum observed CPU throughput (1.5 img/s). Both A and B use log-log axes; batching improves throughput substantially for the more recent Ampere-and-later GPUs (A100, H100) but yields little benefit on CPU or on older/smaller GPU configurations. **C)** Relationship between each configuration’s allocated vCPUs and CUDA core count, with point size encoding peak measured inference throughput (images/sec, see legend) and each point labeled by GPU.

### Comparison of pipeline performance against expert experimentalist

The most rigorous test of our full pipeline would be benchmarking it against expert experimentalists. Under this benchmarking, the complete pipeline, including tissue detection, region-of-interest placement, vessel segmentation, and fibrosis quantification, was compared against expert-manual analysis of the same tissue sections on agreement, coverage, and time. Manual annotation and quantification was performed using established pipelines [29], [30] using Aperio ImageScope software (Leica Biosystems, Wetzlar, Germany); see Methods for details.

Agreement was assessed first. Overlaying the ROIs placed by each method on a representative section, and coloring each ROI by the interstitial fibrosis it yielded, shows that the two approaches recover the same spatial pattern of fibrosis across tissue regions (Fig. 6A). Quantifying this, manual and automated positivity scores were strongly correlated at the section level across 40 matched ROIs (r=0.94, p<0.001; Fig. 6B, matched pairs were determined using *≥* 50% overlap between manual and automated ROIs) and at the tissue level across 10 tissues (r=0.89, p<0.001; Fig. 6C). Because correlation alone cannot exclude a systematic offset between methods, both comparisons were additionally submitted to Bland-Altman analysis (Supp. Fig. 3). At the tissue level there was no significant systematic bias (mean difference, automated minus manual, -0.002; 95% limits of agreement -0.014 to 0.011; t-test p=0.47, Wilcoxon p=0.70). At the section level, however, automated positivity was slightly but significantly lower than manual positivity (mean difference -0.006, i.e. 0.033 versus 0.039 on average, about 16% lower; 95% limits of agreement -0.023 to 0.011; t-test p<0.001, Wilcoxon p<0.001). This offset likely arises in the vessel-exclusion step: the automated analysis removes the model-detected vessel regions, together with the fibrosis they contain, from the tissue area and fibrosis of each ROI, and when the same ROIs were quantified without this exclusion the offset was absent (mean difference -0.001, p=0.57; see Methods). The manual annotators avoided vessels by eye or removed them with the negative annotation tool (see Methods), which need not be as complete as model-based exclusion; however, we did not test this directly.

**Figure 6.**
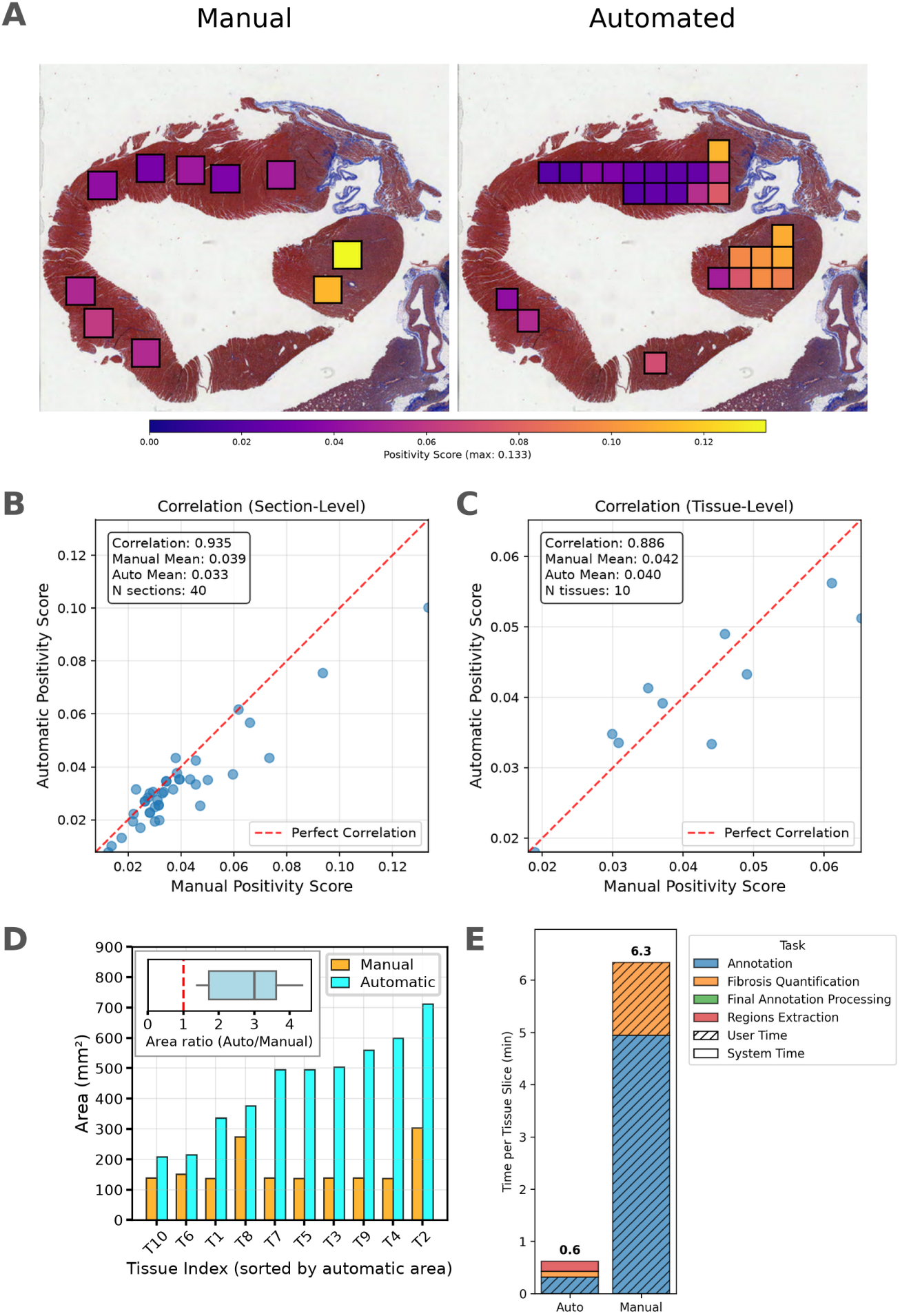
Comparison of whole-pipeline performance against user. **A)** Manual (user) and Automated (pipeline) labeled regions-of-interest on one heart of a representative tissue section (left heart; the color scale, maximum positivity 0.133, is shared with the whole slide). Heat of color in each ROI denotes interstitial fibrosis quantified. Visual inspection shows similar quantification by tissue region. **B)** Section-level comparison of manual and automated quantification (N=40 matched ROIs from 10 sections) shows strong, statistically significant correlation between expert-manual and the automated methods (r=0.94, p<0.001; mean positivity 0.039 manual, 0.033 automated; see Supp. Fig. 3, left, for the corresponding Bland-Altman analysis). **C)** Tissue-level comparison (N=10 tissues; r=0.89, p<0.001; mean positivity 0.042 manual, 0.040 automated; see Supp. Fig. 3, right, for the corresponding Bland-Altman analysis). **D)** Comparison of area covered by each method of quantification across 10 tissues, sorted by automated area processed. Inset) Automated-to-manual area ratio per tissue: the automated method on average covered ∼3x more area than manual annotation. **E)** Comparison of time-taken per tissue section. Automated methodology took ∼90% less total time, and ∼95% less user time compared to manual methodology.

Having established that the two methods are strongly correlated, the remaining advantages are in coverage and time. The automated approach analyzed approximately 3x more tissue area than manual methods (Fig. 6D: per section, inset: aggregate), providing more comprehensive and representative measurements. It did so while requiring ∼90% less total time and ∼95% less active user time per tissue section (Fig. 6E). Collectively, these results show that the autoIF pipeline tracks expert-manual interstitial fibrosis quantification closely (strongly correlated, with a small negative offset at the section level) while significantly increasing throughput and reducing user burden, making it a valuable tool for large-scale histological studies.

### Summary and Implications

In summary, autoIF provides robust and practical vessel exclusion and reprodible expert-level interstitial fibrosis quantification at a fraction of the time and effort. Vessel exclusion forms a critical step in the pipeline because perivascular regions are small but fibrosis-dense: in the median vessel-containing ROI the annotated region covers 2.7% of the tissue but holds 13.7% of its fibrosis (Fig. 1D). Our trained network detected a vessel in 80.1% of vessel-containing images overall (76.7% on held-out images), with a median Dice of 0.75 over correct detections (0.69 held-out, mean over three training seeds), at the level of expert annotations previously described in literature [26], [27]; the models failures concentrate in the smallest vessels, which contribute the least perivascular collagen. Against expert-manual quantification, section- and tissue-level scores correlated strongly (r = 0.94 and 0.89) and agreed without notable bias. The pipeline also covered about 3x more tissue and used about 90% less total time.

These properties make the pipeline useful for biomedical research, where interstitial fibrosis is a common endpoint but is usually scored semi-quantitatively or by hand, which is subjective and varies between observers and methods [1]–[3], [31], [32]. Sampling several times more tissue per section at a fraction of the time makes larger cohorts, more sections per animal and repeated re-analysis practical. A fixed, documented procedure with explicit vessel handling also removes between-observer variation in what counts as interstitial versus perivascular fibrosis, and makes results comparable across studies and laboratories. Because the method is open source and every ROI, vessel mask and fibrosis call can be inspected visually, it can be audited and adapted. It also runs at practical speed on modest hardware (Fig. 5). The pipeline supports future clinical work: the visually verifiable, semi-automated design suits a pathologist-in-the-loop role, where the pipeline proposes ROIs and measurements and an expert confirms them.

## Discussion and Future Directions

In this paper, we proposed a novel mask R-CNN-based histology analysis pipeline and demonstrated the supervised learning-based approach for segmentation of blood vessels towards quantification of interstitial fibrosis in Masson’s trichrome stained sections. Robustness of our pipeline to typical variations in image illumination and stain color was enhanced by training the neural network on augmented labeled data with variations along these axes.

The autoIF pipeline provides a foundational model for future work on cardiac histology, building on earlier digital quantification efforts [3], [33] and following similar specialized approaches in other fields, such as those by Bouteldja et al. (2021) and Hölscher et al. (2023) for renal pathology [1], [34]. One can expect that other neural network architectures (such as U-Net) can be applied to the same problem, potentially yielding further improvements in accuracy or efficiency; an avenue future work will explore. The modular nature of our pipeline facilitates such experimentation and adaptation to different tissue types or staining protocols.

A key advantage of autoIF over proprietary tools such as Genie (Aperio Technologies, Inc., Vista, CA) is its open-source and modifiable nature. Proprietary tools like Genie require new training for each dataset, which can generate variability from lab to lab and limit reproducibility across studies. In contrast, our open-source approach allows researchers to inspect, modify, and adapt the algorithm to their specific needs, promoting transparency and reproducibility in computational pathology. The outputs of the pipeline are also visually verifiable and therefore can be easily checked by pathologists and experimenters allowing for greater confidence in the pipeline and making the results directly interpretable. This is often not the case in end-to-end deep-learning solutions, which remain a black-box in terms of explainability. The trained network itself can also be inspected rather than taken on trust: its first convolutional layer operates on raw pixels and so can be displayed directly (Supp. Fig. 4A), and the deepest convolutional stage of its backbone – the representation the detection heads read – contains channels whose activation falls mostly within annotated vessel regions and is low over the surrounding myocardium (Supp. Fig. 4B,C). Explainability in this pipeline is therefore not only a property of its staged image outputs but something that can be checked inside the learned model. This can help reduce potential skepticism towards deep-learning based systems that might hinder clinical application.

Finally, to promote reproducibility and accelerate future research in this domain, we are making our labeled training images publicly available to support future work, contributing to a growing ecosystem of open-source datasets for computational pathology (e.g., SPIDER, HISTAI) [35], [36]. Additionally, the autoIF algorithm is open source and modifiable, allowing researchers to adapt and extend the pipeline for their specific applications. This commitment to open science stands in contrast to proprietary solutions and enables the broader research community to build upon our work, validate our findings, and contribute improvements to the methodology.

Some potential ways in which our work can be expanded upon include hyperparameter optimization of the network and, as mentioned above, comparison with other network architectures used in image segmentation such as U-Net. Additionally, as described in Methods, the Mask R-CNN is initialized from weights pre-trained on COCO (natural images) rather than on biological imagery; the inherited feature-bank of the network may therefore be further improved by pre-training on biological / histological images [37]. Alternatively, in addition to fine-tuning the network, new filters could potentially be added to account for variability or spectral features the existing filter set may be unable to learn. The pipeline can similarly be extended to study other features of cardiomyopathy, such as for detection of infiltration by immune cells, quantifying the consistency in alignment of cardiomyocytes (which become increasingly disorganized in disease conditions) [38], or the filters of the trained network can be used as feature extractors to train downstream classification algorithms to detect ROIs enriched in disease conditions [39]. Future work can also investigate incorporating dynamic, adaptive, or multi-scale ROI proposal methods [40]–[43] to improve the “trade-off” between tissue coverage and vessel encapsulation.

## Methods

### Tissue processing: sectioning, staining, imaging

Tissues from female Zucker Diabetic Fatty (ZDF) and female and male Wistar rats were fixed in 10% neutral buffered formalin (NBF), embedded into paraffin blocks, and sections were cut at 4 µm thickness by IDEXX Laboratories (Columbia, MO, USA) and used for histopathology as described previously [29], [30]. The heart sections were stained with Masson’s Trichrome using established protocols at the IDEXX Laboratories (Columbia, MO, USA). The stained sections were scanned using the Aperio CS Slide Scanner by WSI Analytics Lab, Department of Pathology and Anatomical Sciences, University of Missouri, Columbia, MO, USA. Scanned sections were visualized using Aperio ImageScope (Leica Biosystems, Wetzlar, Germany) for manual analyses.

### Tissue Detection

Tissue Thresholding and Manual Annotation Tissue regions were identified through automated image thresholding followed by manual user annotation. Whole slide images were downsampled by a factor of 100 for computational efficiency using the SlideIO library, and the downsampled image was converted to grayscale using OpenCV. A logarithmic transformation was applied to the grayscale image to normalize intensity variations across the tissue and enhance contrast, with the resulting log-transformed image rescaled to the 8-bit range (0-255).

Otsu’s method [44] was then applied to automatically determine an optimal threshold value using OpenCV generating a binary tissue mask where tissue regions were identified as pixels with intensity below the threshold. This automated thresholding approach provided an initial segmentation of tissue-containing regions while excluding background areas. The binary mask was then refined with a 2×2 binary dilation (to fill holes within the mask and attempt to connect disjoint sections from the same tissue), followed by connected-component labeling to identify individual candidate tissue regions; components smaller than 10,000 pixels² were discarded as noise.

Following automated thresholding, extracted tissue slice masks were manually annotated by users to assign specific tissue type (e.g., heart, lung, kidney, etc.), and merge any fragmented tissue pieces to the same label. The manual annotations were converted to labeled masks where each pixel was assigned a tissue type identifier corresponding to the annotated region. These labeled masks were stored as NumPy arrays for downstream processing. The labeled masks served as ground truth for subsequent region suggestion and vessel detection tasks. Tissue type information was stored in CSV format, containing tissue identifiers and corresponding tissue type classifications.

### Training Dataset Generation

#### Image extraction

An ROI frame size of 700 *µ*m × 700 *µ*m was based on the regions we have drawn by hand in our earlier interstitial fibrosis analyses of this tissue [29], [30], then adapted to match the distribution of vessel sizes measured here and to increase coverage across the uneven shape of the tissue sections. Figure 6A shows the pipeline’s ROIs and manually placed ROIs following that earlier practice on the same section, for direct comparison. This size reflects a trade-off. A frame must be large enough to contain a whole vessel together with its perivascular cuff, since a vessel straddling a frame boundary would have part of its perivascular collagen counted as interstitial in the neighboring frame – the very confound the pipeline exists to remove. Against that, smaller frames tile irregular tissue more closely, wasting less area at the tissue margin and resolving regional variation in fibrosis more finely. Measuring every expert-drawn vessel label confirms the chosen frame sits on the accommodating side of this trade-off: the largest dimension of a labeled vessel has a median of 126 *µ*m and a 99th percentile of 571 *µ*m, and 1200 of 1203 labels (99.8%) fall under the 700 *µ*m frame – roughly six times the median vessel and comfortably above the extreme tail (Supp. Fig. 5). A smaller 500 *µ*m frame would still contain 1180 of 1203 labels (98.1%), so there is room to tile more finely before truncation becomes common.

The whole-slide images (native resolution: 0.2476 micrometers/pixel) were downsampled 4x to improve processing (ROI resolution: 0.9904 micrometers/pixel). Accordingly, downsampled ROI images of 706 x 706 pixels were extracted. ROIs were selected by tiling the tissue in a non-overlapping manner, and with an exclusion distance of 100 *µ*m from the edges of the tissue. Because the endocardium and pericardium both lie at tissue borders, this single edge-exclusion step removes endocardial and pericardial collagen from consideration, leaving perivascular collagen as the only non-interstitial compartment that still has to be segmented out. The following python libraries were used for this process:

- Slide file reading and ROI extraction: SlideIO
- Image processing and saving: OpenCV, NumPy, Matplotlib, Pillow

#### Expert annotation

A total of 534 non-overlapping ROI-images were labeled by four expert annotators using the LabelBox platform (www.labelbox.com), who drew each vessel as an n-sided polygon (1203 vessel labels in total, pooled over the four annotators); 303 of the 534 images were labeled by more than one annotator. Labeling data was exported from LabelBox in ‘ndjson’ format for downstream analysis in Python, and all annotations were reviewed and approved in Labelbox before use. Where more than one annotator labeled an image, the polygons of all annotators were combined (union) to form the training mask (overlapping polygons were merged into a single instance); images with no polygons from any annotator, including those whose label was marked as skipped in LabelBox, were treated as negative. The same union mask served as the ground truth for evaluation. The location of 524 of the 534 labeled ROIs on their slides is shown in Supplemental Figure 6.

#### Assessment of labeling quality (Dice Coefficient)

To evaluate inter-rater reliability and quantify agreement between independent human annotators, the Dice similarity coefficient (DSC) was calculated on vessel boundary delineations. For images labeled by more than two annotators, the DSC was computed separately for every pair of annotators; the pooled statistic is the median over (image, annotator-pair) comparisons in which both annotators labeled at least one vessel, and comparisons in which neither annotator labeled a vessel (DSC undefined) were counted only in the presence/absence analysis. The DSC measures the spatial overlap between two binary segmentation masks, X and Y, defined as:

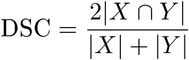

where the numerator represents the intersection of the segmented pixel areas, and the denominator represents the sum of the total pixels labeled by each annotator. High DSC values indicate strong concordance in region definition, providing a validated metric to quantify the similarity of manual annotations prior to model training [45].

### Mask R-CNN for detecting blood vessels

To automatically detect and segment blood vessels within Masson’s Trichrome-stained cardiac tissue sections, we finetuned a pre-trained Mask R-CNN, an instance segmentation architecture. Mask R-CNN extends Faster R-CNN [46] by adding a parallel mask prediction branch alongside the existing bounding box classification and regression branches, enabling pixel-level demarcation of complex histological structures. By isolating vascular boundaries with high spatial precision, the network enables the exclusion of perivascular collagen prior to interstitial fibrosis quantification.

#### Network architecture

The blood vessel detection model is built upon a Mask R-CNN framework utilizing a ResNet-50 backbone [47] paired with a Feature Pyramid Network (FPN) [48] for multiscale feature extraction. The architecture processes input RGB ROI images (in our case, 706 × 706 × 3 pixels, see Image extraction above) through a Region Proposal Network (RPN) to generate candidate object bounding boxes. Region of Interest Align (RoIAlign) is applied to extract uniform feature maps from candidate regions without quantization loss. These features are subsequently routed into two parallel branches: a fully connected head for bounding box regression and class probability estimation, and a convolutional head dedicated to generating pixel-wise binary segmentation masks for vessel boundaries. See Fig. 1E for network structure schematic.

The model was obtained from the torchvision implementation of Mask R-CNN (torchvision.models.detection.maskrcnn_resnet50_fpn), instantiated with the COCO_V1 weight specification: the ResNet-50 backbone, FPN, Region Proposal Network, and the box and mask head layers were initialized from a Mask R-CNN pre-trained on the COCO detection dataset and then fine-tuned on our labeled data. The box and mask predictors supplied by torchvision for its default 91-class COCO task are discarded and rebuilt for two classes (background and vessel) using FastRCNNPredictor and MaskRCNNPredictor, the latter with a 256-unit hidden layer; these two predictors are randomly initialized. Only the final three stages of the ResNet-50 backbone are trainable, with the stem and first residual stage frozen; and all backbone batch-normalization layers are frozen at their pre-trained statistics.

#### Training

Training was conducted using PyTorch (2.9.1, torchvision 0.24.1) with CUDA acceleration on a single NVIDIA L4 GPU. The 534 labeled ROI-images were randomly split (seed 0) into 427 training images (80%) and 107 held-out validation images (20%); augmented samples (below) were generated from the training images only. The model was optimized using stochastic gradient descent (momentum 0.9, weight decay 0.0005) with a base learning rate of 0.005 defined for a batch size of 2, scaled linearly to 0.01 for the batch size of 4 used here. The learning rate was increased linearly from 0.1% of this value over the first epoch (269 iterations) and then decayed with a cosine schedule to zero over the remaining iterations (schedule stepped once per iteration); gradient norms were clipped at 10, and a batch with a non-finite loss would have been skipped (none occurred). The network was trained for 90 epochs of 269 iterations. The validation loss (the Mask R-CNN classification, box-regression, mask and region-proposal losses summed over the 27 validation batches of un-augmented validation images) was computed after every epoch, and the checkpoint with the lowest validation loss was kept for all reported results.

#### Data Augmentation Strategy

To improve model generalization and account for limited labeled data, two kinds of augmentation were used: synthetic samples generated once before training and added to the training set, and random transformations applied on the fly to every training image in every epoch. Neither was applied to the validation images, and the synthetic samples were generated from the training split only.

Pre-generated synthetic samples. 854 images (2.0 times the 427 training images) were drawn at random with replacement from the training images; 30% of the draws (256) were converted into negative samples and the remaining 598 were used for artificial-vessel synthesis. Negative samples were created by filling the labeled vessel regions with white and assigning an empty mask (for an already vessel-free ROI this yields an unchanged copy). Artificial-vessel samples were created, for draws whose source image contained vessels, by copying the annotated vessel pixels, applying a random rotation (uniform over 360°), scaling (0.25-3×) and translation (up to 50% of the image size) to the copy, and pasting it onto the same ROI, so that the new image contains the original vessels plus a transformed copy, with the mask updated accordingly; 390 of the 598 draws contained a vessel and produced a sample. In total 646 synthetic images (256 negative, 390 artificial-vessel) were saved to disk before training (see Fig. 3A for examples), giving a training set of 427 + 646 = 1,073 images, 2.5 times the number of original training images.

On-the-fly transformations. Every training image, original or synthetic, was passed through the following transformations at every epoch, using torchvision.transforms.v2 and custom implementations that act identically on image and mask:

- horizontal flip (probability 0.5),
- vertical flip (probability 0.5),
- rotation by 90° or 270° (probability 0.5),
- shear (angle uniform within ±20°, probability 0.5), and
- color jitter to simulate staining variation (applied to the image only, always applied, with random adjustments of brightness ±0.2, contrast ±0.2, saturation ±0.2 and hue ±0.1).

Instances and data loading. Each training mask was converted into instances by labeling the connected components of the union mask (see Expert annotation); each instance defines a bounding box, a binary mask and the single class “vessel”. Data were loaded with PyTorch DataLoaders using a batch size of 4, 7 worker processes (CPU cores minus one) and pinned memory, with seeded shuffling.

#### Network Performance Evaluation

To assess the segmentation performance of the Mask R-CNN model, predictions were made for all 534 labeled ROI-images (without augmentation) and scored against the expert ground-truth masks. Results are reported over all 534 images, which include the 427 training images and are therefore optimistic, and over the 107 held-out validation images alone (the same seed-0 80/20 split used for training). No cross-validation was performed. To gauge seed-to-seed variation, the held-out Dice and IoU were additionally measured after retraining with three training seeds (0, 1, 2; identical 80/20 split and recipe) on an NVIDIA RTX A6000 GPU, and are reported as the mean of the per-seed medians; all other results are from the single seed-0 run on the L4 GPU described above. Prediction accuracy was quantified using pixel-wise accuracy, Intersection over Union (IoU), the Dice similarity coefficient (DSC, see “Methods - Assessment of Labeling Quality” for definition), and confidence separation, each measured against the expert ground truth, which for images labeled by more than one annotator is the union mask described under Expert annotation. Additionally, inference execution speed was evaluated on both standard CPU and GPU hardware configurations to measure computational efficiency.

Mask R-CNN returns a set of instance masks, each with an associated confidence score. For scoring, instances with a score at or below a threshold of 0.7 were discarded, the soft mask of each remaining instance was binarized at 0.5, and the pixel-wise union of these masks formed the predicted vessel mask *P̂* of the image; an image with no remaining instance has an empty predicted mask and counts as “no vessel detected”. The score threshold was chosen from a sweep over {0.0, 0.1, 0.3, 0.5, 0.7, 0.9} as the value maximizing the mean IoU over all 534 images (mean IoU 0.614 and mean Dice 0.683 at 0.7, versus 0.531 and 0.613 at 0.3, 0.588 and 0.664 at 0.5, and 0.500 and 0.532 at 0.9). Because this sweep used all labeled images, including the training images, the threshold was tuned on data that overlap the training set, and the reported metrics are optimistic accordingly; the same threshold was used for the ROI predictions of the downstream analyses. Let *G* denote the binary ground-truth mask. Over the *N*_pix_ pixels of an image:

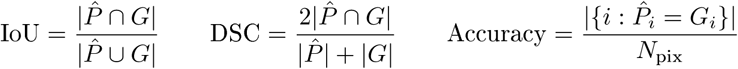

Confidence separation was computed from the predicted mask as the difference between the mean predicted value inside and outside the ground-truth vessel region, where *P* = *P̂* (*P_i_* = 1 for predicted vessel pixels, 0 otherwise):

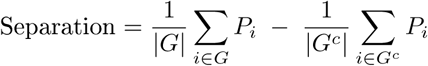

It therefore ranges from *−*1 to 1 and, because the predicted mask is binary, equals the fraction of ground-truth vessel pixels covered by the prediction minus the fraction of background pixels covered by it, with larger values indicating better separation of vessel from background; it is defined as 0 for images without a ground-truth vessel or without a predicted vessel. At the image level, an image was counted as having a detected vessel if the predicted mask contained any pixel; for images with a ground-truth vessel the detection was called correct if the predicted mask overlapped the ground truth by at least one pixel, mislocalized if it did not, and the vessel was counted as missed if the predicted mask was empty. For vessel-free images the overlap metrics are 1 for an empty predicted mask and 0 otherwise.

### Evaluation of full pipeline against user-generated analysis

#### User annotation and processing

To determine interstitial fibrosis, after scanning Masson’s Trichrome-stained slides, Aperio ImageScope was used to annotate interstitial images at 15× zoom, avoiding perivascular staining or removing blood vessels using the negative annotation tool when not possible to outright avoid a vessel (in-line with previous work [29], [30]). The built-in algorithm Positive Pixel Count (V9) was used with the following parameters to determine percent fibrosis (hue value: 0.0, hue width: 0.154, color saturation threshold: 0.04). Positivity values (positive/total pixels) were analyzed on both a single ROI-basis and also averaged over all regions from a single tissue to determine interstitial fibrosis.

#### Comparison of quantified interstitial fibrosis

To evaluate full-pipeline performance against expert human analysis, automated and manual interstitial fibrosis quantifications were compared at both localized region-of-interest (ROI) and whole-tissue levels. Overlapping ROIs (>=50% area overlap) were extracted from representative tissue sections, and interstitial fibrosis positivity scores were computed following automated vessel exclusion. Concordance between automated and manual measurements across individual ROIs and whole tissue sections was assessed using Pearson correlation coefficients. To determine agreement and identify potential systematic bias across the measurement range, Bland-Altman residual analysis was performed on section- and tissue-level positivity scores. Automated positivity is the vessel-corrected fibrosis percentage of each ROI divided by 100, i.e. the fibrotic area outside the predicted vessel mask divided by the ROI area minus the predicted vessel area; the manual positivity is the Positive Pixel Count positivity of the manually drawn region (see above). The Bland-Altman mean differences were tested against zero with a one-sample t-test and a Wilcoxon signed-rank test. Furthermore, comparative metrics for total processing time, active user time, and total sampled tissue area were calculated to benchmark efficiency gains relative to manual annotation. The automated values reported in this section were obtained with the final vessel-detection model (score threshold 0.7; the weights and the threshold were changed together between model versions, so their individual effects were not separated) applied to the identical set of 1428 ROIs, 40 matched sections and 10 tissues used in an earlier version of this comparison.

## Data and code availability

The autoIF source code is available at https://github.com/pulakatlab/autoIF (MIT license). The 13 whole-slide images, the 534 labeled ROI images with their vessel masks, the expert annotations (annotators anonymized), the evaluation outputs and the trained Mask R-CNN checkpoint are deposited on Zenodo (https://doi.org/10.5281/zenodo.22731150; CC-BY-4.0). The trained model weights and a model card are also available on the Hugging Face Hub (https://huggingface.co/abuzarmahmood/autoIF-vessel-maskrcnn).

## Ethics statement

All animals were cared for in accordance with the Guide for the Care and Use of Laboratory Animals (National Institutes of Health publication 85-23). The animal procedures that generated the tissues analyzed here were reviewed and approved by the University of Missouri Institutional Animal Care and Use Committee (IACUC), as described in the studies from which the tissues derive [29], [30] (University of Missouri IACUC Protocol 9072 in [30]).

## Acknowledgements

We are grateful for the compute allocation “MED250058: CNN-based semi-automated evaluation of fibrosis in histological cardiac sections” to AM and LP through NSF: ACCESS-CI which was critical for data processing and model training for this project.

---

**Supplemental Figure 1.**
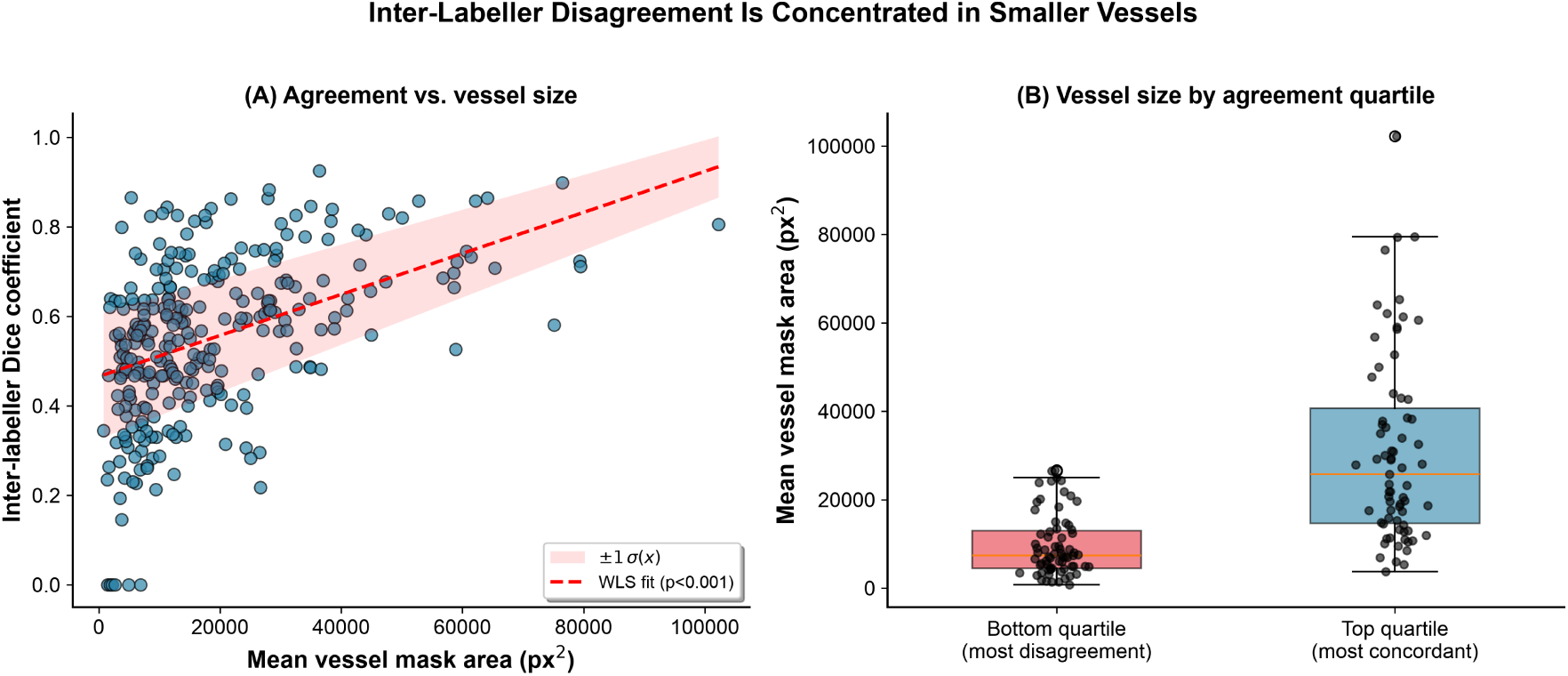
Inter-labeler disagreement is concentrated in smaller vessels. **A)** Mean vessel mask area (px^2^) plotted against inter-labeler Dice coefficient for the 282 (image, annotator-pair) comparisons in which both annotators scored the image as vessel-positive. The shaded band shows *±*1*σ*(*x*) from the weighted-least-squares model, and its narrowing is the size-dependence of agreement made visible. **B)** Vessel mask area for the bottom quartile of agreement (most disagreement, median 7,376 px^2^, N=71) versus the top quartile (most concordant, median 25,754 px^2^, N=71).

**Supplemental Figure 2.**
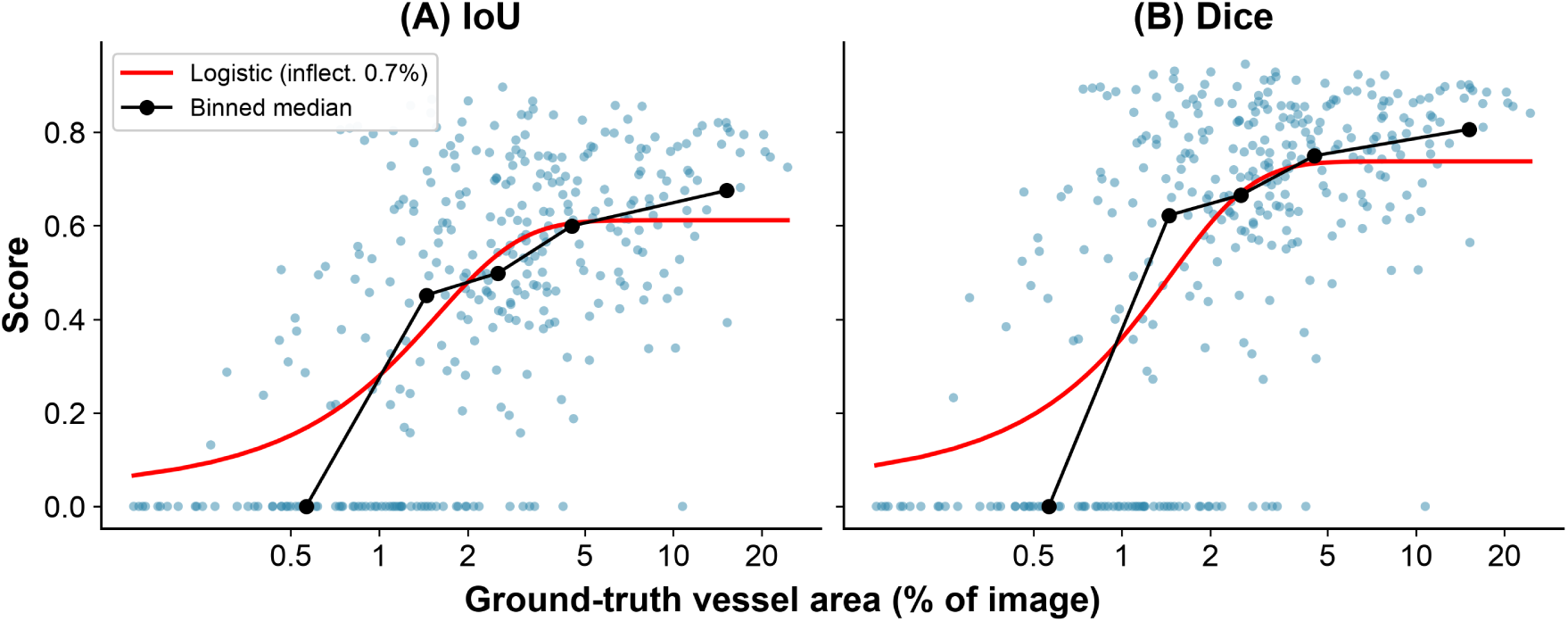
Model prediction accuracy scales with ground-truth vessel size. IoU (**A**) and Dice (**B**) scores are plotted against the fraction of image area occupied by the ground-truth label, on a logarithmic axis, for the 341 vessel-containing images (all-image evaluation, including training images). The 193 vessel-free images are excluded because both metrics are degenerate at zero ground-truth area, being defined as 1.0 for an empty-versus-empty comparison (172 images) and 0 when any region is predicted (21 images). A bounded logistic fit (red curve) places the transition from near-zero to higher scores at approximately 0.7% of image area (0.71% for IoU, 0.72% for Dice), and binned medians (black; quintiles of ground-truth area) show a similar transition without assuming a functional form. Above that point scores increase only gradually: the fitted plateau is an IoU of 0.61 and a Dice of 0.74, and the binned medians of the three largest quintiles are 0.50-0.68 (IoU) and 0.67-0.81 (Dice). Nearly all zero-score cases (points along y = 0; 72 of 341 images) occur at the smallest ground-truth areas: 60% of images in the lowest size quintile score zero (41 of 68), against 1.4% in the highest (1 of 69), indicating that prediction failures are concentrated on the sparsest, smallest-labeled vessels rather than being distributed across vessel sizes. Because interstitial fibrosis quantification depends on excluding the area occupied by perivascular fibrosis, and the images of the lowest size quintile contain only 3.0% of the total labeled vessel area, their occasional misdetection is unlikely to meaningfully affect downstream interstitial fibrosis measurements, although we did not test this directly. How the fibrosis scores of the full pipeline compare with manual quantification is examined in the “Comparison of pipeline performance against expert experimentalist” section.

**Supplemental Figure 3.**
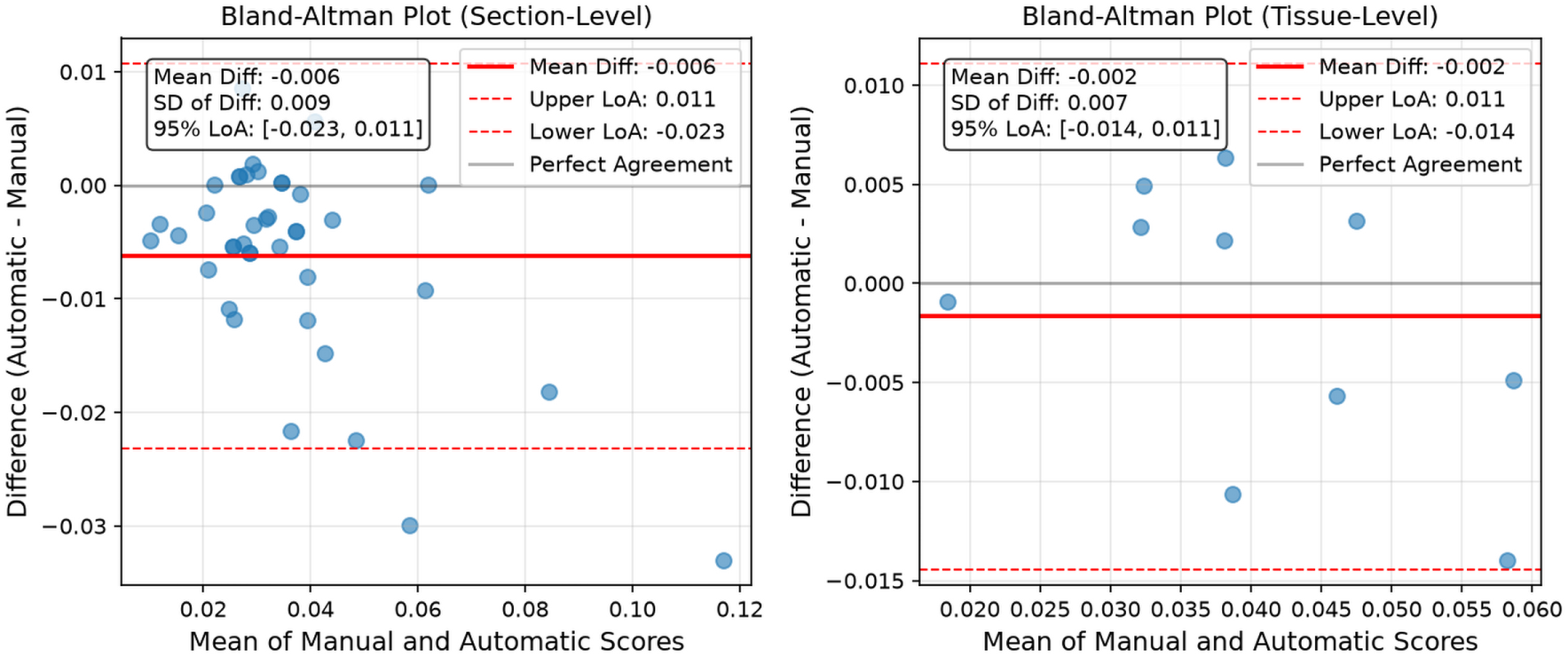
Bland-Altman analysis of automated vs. manual interstitial fibrosis positivity scores. Left) Section-level agreement (N=40 overlapping ROI matches, >=50% spatial overlap). Right) Tissue-level agreement (N=10 tissues). Solid red line marks the mean difference (Automatic minus Manual); dashed red lines mark the 95% limits of agreement. At the section level the mean difference is -0.006 (95% limits of agreement -0.023 to 0.011; t-test p<0.001, Wilcoxon p<0.001): automated positivity is lower than manual by about 16% of the manual mean (0.039). At the tissue level the mean difference is -0.002 (limits -0.014 to 0.011; p=0.47 and 0.70) and there is no significant systematic bias. The section-level offset likely arises from differences in the vessel-exclusion step between manual and automated analyses (see Methods).

**Supplemental Figure 4.**
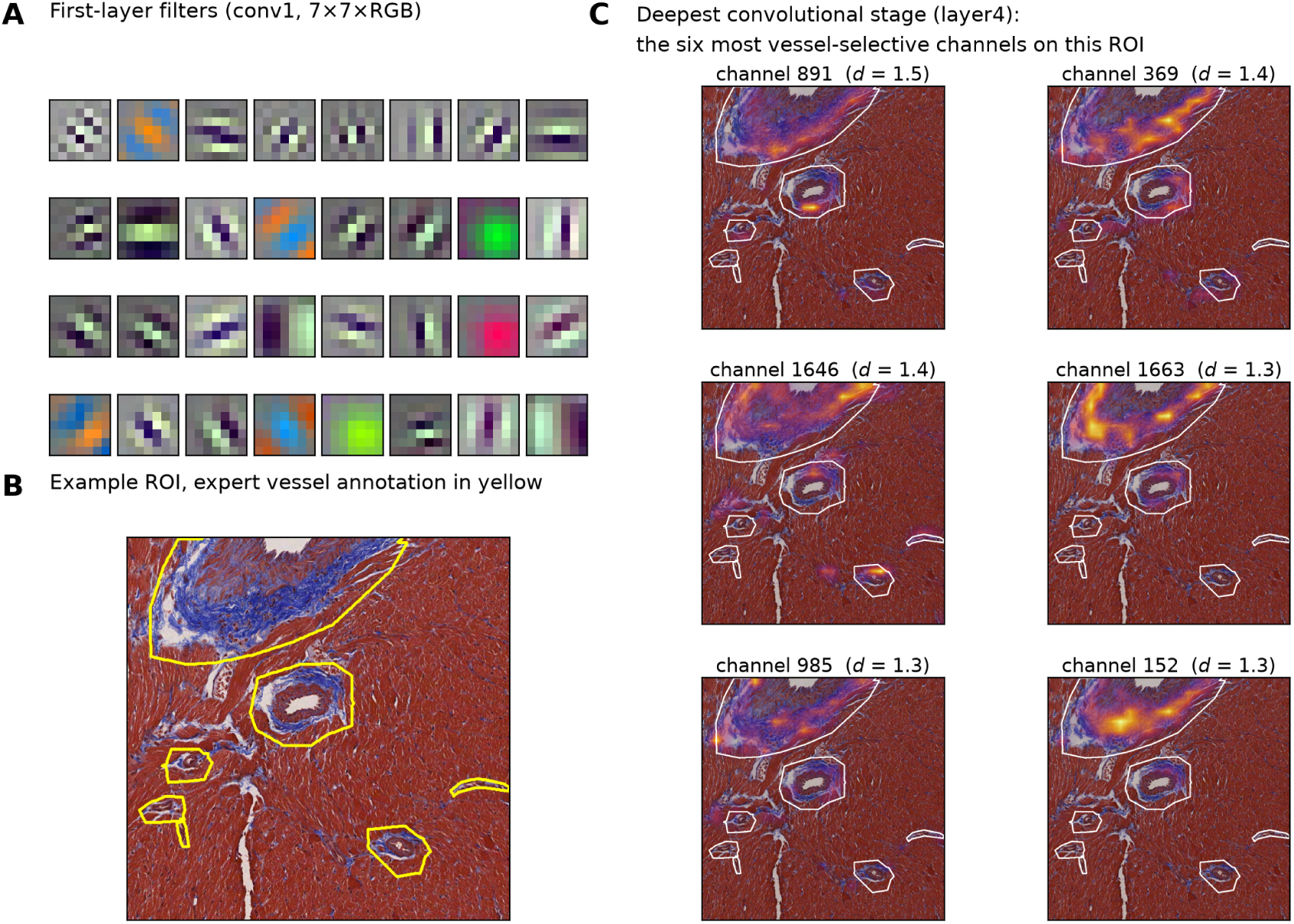
Direct inspection of the trained vessel-detection network. **A)** The 32 highest-energy of the 64 filters in the first convolutional layer (conv1, 7x7 over RGB), each scaled independently to its own range. Because this layer acts on raw pixels its weights can be shown as images: the bank is dominated by oriented edge detectors together with blue/orange color-opponent filters, the axis along which Masson’s Trichrome separates collagen from muscle, and a few near-uniform green or magenta filters. These weights come from the COCO-pretrained checkpoint and are frozen during training (see Methods), so the bank is inherited rather than learned from our labeled data. **B)** The ROI with the largest annotated vessel area among all 534 labeled ROIs (122,163 px, 24.5% of the ROI; a training image, segmented at IoU 0.72); expert annotation (union of annotators) in yellow. **C)** Activation of the deepest convolutional stage of the backbone (layer4, 2048 channels at 25x25 – the last convolutional stage before the fully connected box head), upsampled and overlaid on that ROI, for the six channels most selective for the annotation. Selectivity *d* is a channel’s mean activation inside the annotation minus its mean outside, in units of that channel’s own standard deviation; it is the hidden-layer analogue of the confidence separation reported for the output in Fig. 4F. The six channels have *d* = 1.3-1.5 against a median of 0.18 across all 2048 channels; their activation lies mostly within the annotated regions, is strongest in the large annotated region at the top of the ROI and weaker over the smaller vessels. Weights of the deeper layers are not shown: a layer4 kernel is 3x3 over 512 input channels and has no image-space interpretation, whereas its activation on a real ROI does.

**Supplemental Figure 5.**
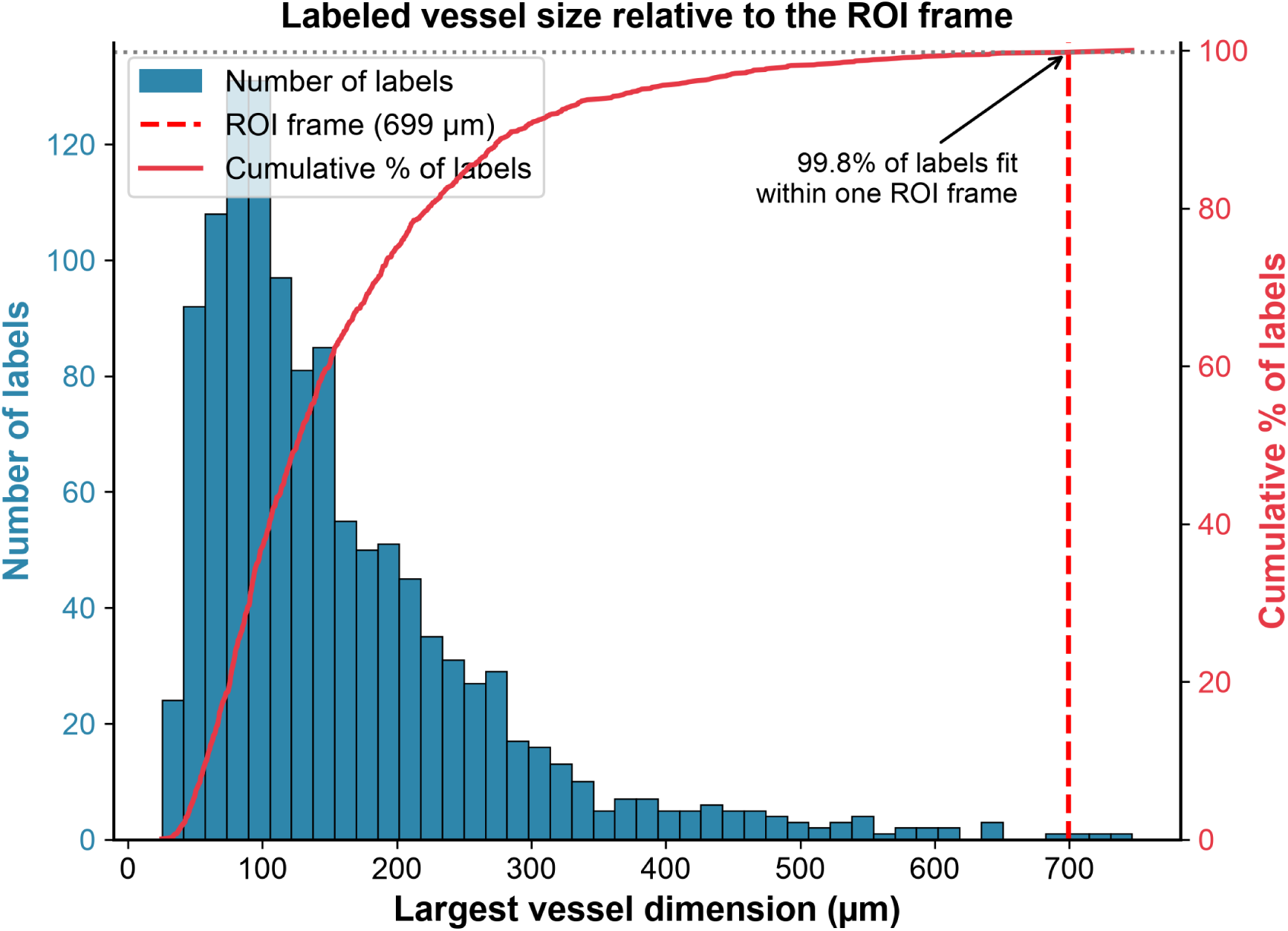
Labeled vessel size relative to the ROI frame. Largest dimension (maximum Feret diameter) of each of the 1203 expert-drawn vessel labels (polygons, pooled over all four annotators) in the 534-image labeled set, measured from the annotation polygons and converted to microns at 0.9904 µm/px. Bars (left axis) show the distribution of largest vessel dimension (median 125.7 µm); the red line (right axis) shows the same data as a cumulative distribution. Dashed red line marks the 700 µm ROI frame: 1200 of 1203 labels (99.8%) are smaller than the frame, so vessels are rarely truncated by ROI tiling.

**Supplemental Figure 6.**
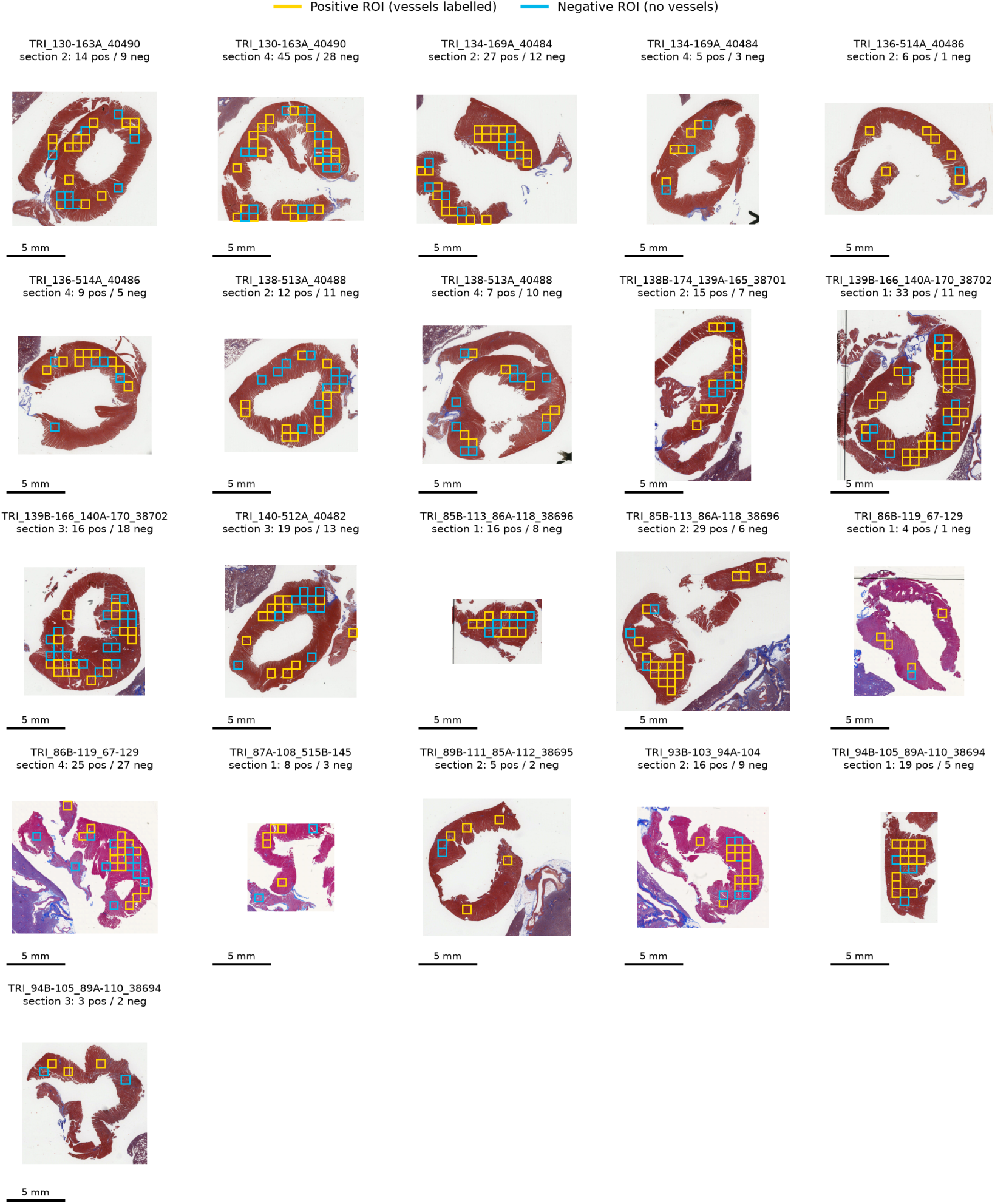
Location of the labeled ROIs on the heart sections, with ROI boundaries colored by label status. Yellow boundaries mark vessel-positive ROIs and cyan boundaries mark vessel-negative ROIs (no vessels labeled); only labeled ROIs are drawn. Each panel is one heart section cropped to the heart tissue (21 sections from 13 slides) and titled with the slide identifier, the section number and the number of positive (pos) and negative (neg) ROIs drawn on it. All panels are shown at the same scale (scale bar, 5 mm). 524 of the 534 labeled ROIs (333 positive, 191 negative) are drawn. For three slides (TRI_86B-119_67-129, TRI_87A-108_515B-145 and TRI_93B-103_94A-104; 95 ROIs) the slide file available for display is a different export of the slide (portrait orientation, 0.262 instead of 0.248 *µ*m/px) from the one on which the ROI coordinates were recorded, so the recorded coordinates cannot be applied to it directly; the ROIs of these slides were therefore located by matching each ROI image to the slide image (93 of 95 placed; median correlation of the match 0.84, minimum 0.54).

**Supplemental Table 1.**
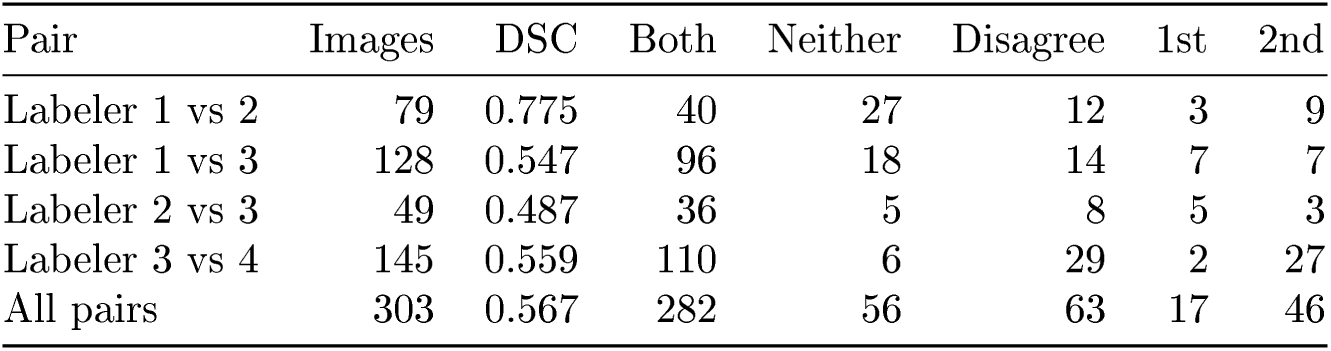
Inter-rater agreement for each pair of annotators (annotators are identified by number, as in Figure 2). Each row counts (image, annotator-pair) comparisons over the images labeled by both members of the pair (Images, summing to 401 comparisons over 303 distinct images labeled by more than one annotator). DSC is the median Dice coefficient over the comparisons in which both annotators labeled at least one vessel (Both). Neither, both annotators marked the image as vessel-free; Disagree, only one annotator labeled a vessel, split into images that only the first-named annotator (1st) or only the second-named annotator (2nd) labeled. The All pairs row pools the comparisons (303 images; median DSC 0.567).

| Pair | Images | DSC | Both | Neither | Disagree | 1st | 2nd |
|---|---|---|---|---|---|---|---|
| Labeler 1 vs 2 | 79 | 0.775 | 40 | 27 | 12 | 3 | 9 |
| Labeler 1 vs 3 | 128 | 0.547 | 96 | 18 | 14 | 7 | 7 |
| Labeler 2 vs 3 | 49 | 0.487 | 36 | 5 | 8 | 5 | 3 |
| Labeler 3 vs 4 | 145 | 0.559 | 110 | 6 | 29 | 2 | 27 |
| All pairs | 303 | 0.567 | 282 | 56 | 63 | 17 | 46 |

## References

[1] Hölscher DL, et al. Next-generation morphometry for pathomics-data mining in histopathology. Nat Commun. 2023;14:470.

[2] Winters J, von Braunmuhl ME, Zeemering S, Gilbers M, Brink TT, Scaf B, et al. JavaCyte, a novel open-source tool for automated quantification of key hallmarks of cardiac structural remodeling. Sci Rep. 2020 Nov 18;10(1):20074.

[3] Daunoravicius D, Besusparis J, Zurauskas E, Laurinaviciene A, Bironaite D, Pankuweit S, et al. Quantification of myocardial fibrosis by digital image analysis and interactive stereology. Diagnostic Pathology. 2014 Jun 9;9(1):114.

[4] Kong P, Christia P, Frangogiannis NG. The pathogenesis of cardiac fibrosis: a review of recent progress. Cell Mol Life Sci. 2022;79(4):1–18.

[5] González A, López B, Ravassa S, San José G, Latasa I, Butler J, Díez J. Myocardial Interstitial Fibrosis in Hypertensive Heart Disease: From Mechanisms to Clinical Management. Hypertension. 2024;81(2):218–228.

[6] Nauffal V, Di Achille P, Klarqvist MDR, Cunningham JW, Hill MC, Pirruccello JP, Weng LC, Morrill VN, Choi SH, Khurshid S, Friedman SF, Nekoui M, Roselli C, Ng K, Philippakis AA, Batra P, Ellinor PT, Lubitz SA. Genetics of myocardial interstitial fibrosis in the human heart and association with disease. Nat Genet. 2023;55(5):777–786.

[7] 3DVascNet: an automated software for segmentation and quantification of vascular networks in fluorescence microscopy images. 2024.

[8] Deep learning-based histopathological assessment of tubulointerstitial injury. Commun Med. 2024;4:31.

[9] Deep-learning-based characterization of tumor-infiltrating lymphocytes in breast cancers from histopathology images and multiomics data. JCO Clin Cancer Inform. 2020;4:480–490.

[10] Machine learning methods for histopathological image analysis: a review. 2024.

[11] Stain normalization methods for histopathology image analysis: a comprehensive review and experimental comparison. 2023.

[12] Mubarak M. Move from Traditional Histopathology to Digital and Computational Pathology: Are we Ready? Indian J Nephrol. 2022;32(5):414–5.

[13] Imran MT, Shafi I, Ahmad J, Butt MFU, Villar SG, Villena EG, et al. Virtual histopathology methods in medical imaging - a systematic review. BMC Medical Imaging. 2024 Nov 26;24(1):318.

[14] Ma Y, Jamdade S, Konduri L, Sailem H. AI in Histopathology Explorer for comprehensive analysis of the evolving AI landscape in histopathology. npj Digit Med. 2025 Mar 12;8(1):156.

[15] Bahadir CD, Omar M, Rosenthal J, Marchionni L, Liechty B, Pisapia DJ, et al. Artificial intelligence applications in histopathology. Nat Rev Electr Eng. 2024 Feb;1(2):93–108.

[16] M.N. Gurcan, L.E. Boucheron, A. Can, A. Madabhushi, N.M. Rajpoot, B. Yener, Histopathological image analysis: a review, IEEE Rev. Biomed. Eng. 2 (2009) 147–171, 10.1109/RBME.2009.2034865.

[17] Sridharan D, Pracha N, Dougherty JA, Akhtar A, Alvi SB, Khan M. A One-Stop Protocol to Assess Myocardial Fibrosis in Frozen and Paraffin Sections. Methods and Protocols. 2022 Feb;5(1):13.

[18] A. Krizhevsky, I. Sutskever, G.E. Hinton, ImageNet classification with deep convolutional neural networks, Adv. Neural Inf. Process. Syst. (2012) 1–9, 10.1016/j.protcy.2014.09.007.

[19] How much off-the-shelf knowledge is transferable from natural images to histopathology images? PLOS ONE. 2020;15(10):e0240530.

[20] Campanella G, Hanna MG, Geneslaw L, et al. Clinical-grade computational pathology using weakly supervised deep learning on whole slide images. Nat Med. 2019;25:1301–1309.

[21] Hermsen M, de Bel T, den Boer M, et al. Deep learning-based histopathologic assessment of kidney tissue. J Am Soc Nephrol. 2019;30(10):1968–1979.

[22] Gratz D, Winkle AJ, Dalic A, Unudurthi SD, Hund TJ. Computational tools for automated histological image analysis and quantification in cardiac tissue. MethodsX. 2020 Jan 1;7:100755.

[23] Fu X, Liu T, Xiong Z, Smaill BH, Stiles MK, Zhao J. Segmentation of histological images and fibrosis identification with a convolutional neural network. Computers in Biology and Medicine. 2018 Jul 1;98:147–58.

[24] He K, Gkioxari G, Dollár P, Girshick R. Mask R-CNN. In: 2017 IEEE International Conference on Computer Vision (ICCV). 2017. p. 2980–2988.

[25] Stoker ME, Gerdes AM, May JF. Regional differences in capillary density and myocyte size in the normal human heart. Anat Rec. 1982;202(2):187–191. doi:10.1002/ar.1092020203

[26] Wong J, et al. Effects of Interobserver and Interdisciplinary Segmentation Variabilities on CT-Based Radiomics for Pancreatic Cancer. Sci Rep. 2021.

[27] Covert EC, Fitzpatrick K, Mikell J, Kaza RK, Millet JD, Barkmeier D, et al. Intra- and inter-operator variability in MRI-based manual segmentation of HCC lesions and its impact on dosimetry. EJNMMI Phys. 2022;9:90. doi:10.1186/s40658-022-00515-6

[28] Wang Y, Hu Y, Chen S, Deng H, Wen Z, He Y, et al. Improved automatic segmentation of brain metastasis gross tumor volume in computed tomography images for radiotherapy: a position attention module for U-Net architecture. Quant Imaging Med Surg. 2024;14(7):4475–4489.

[29] Lum-Naihe K, Toedebusch R, Mahmood A, Bajwa J, Carmack T, Kumar SA, Ardhanari S, DeMarco VG, Emter CA, Pulakat L. Cardiovascular disease progression in female Zucker Diabetic Fatty rats occurs via unique mechanisms compared to males. Sci Rep. 2017;7:17823.

[30] Belenchia AM, Boukhalfa A, DeMarco VG, Mehm A, Mahmood A, Liu P, Tang Y, Gavini MP, Mooney B, Chen HH, Pulakat L. Cardiovascular Protective Effects of NP-6A4, a Drug with the FDA Designation for Pediatric Cardiomyopathy, in Female Rats with Obesity and Pre-Diabetes. Cells. 2023;12(10):1373.

[31] Abecasis J, Cortez-Dias N, Pinto DG, Lopes P, Madeira M, Ramos S, Gil V, Cardim N, Félix A. Quantitative assessment of myocardial fibrosis by digital image analysis: An adjunctive tool for pathologist “ground truth”. Cardiovasc Pathol. 2023;65:107541. doi:10.1016/j.carpath.2023.107541

[32] Schipke J, Brandenberger C, Rajces A, Manninger M, Alogna A, Post H, Mühlfeld C. Assessment of cardiac fibrosis: a morphometric method comparison for collagen quantification. J Appl Physiol (1985). 2017;122(4):1019–1030. doi:10.1152/japplphysiol.00987.2016

[33] Gho JMIH, Es R van, Stathonikos N, Harakalova M, Rijdt WP te, Suurmeijer AJH, et al. High Resolution Systematic Digital Histological Quantification of Cardiac Fibrosis and Adipose Tissue in Phospholamban p.Arg14del Mutation Associated Cardiomyopathy. PLOS ONE. 2014 Apr 14;9(4):e94820.

[34] Bouteldja N, Klinkhammer BM, Bülow RD, et al. Deep Learning-Based Segmentation and Quantification in Experimental Kidney Histopathology. J Am Soc Nephrol. 2021;32(1):52–68.

[35] Nechaev D, Pchelnikov A, Ivanova E. SPIDER: A Comprehensive Multi-Organ Supervised Pathology Dataset and Baseline Models [Internet]. arXiv; 2025 [cited 2025 Aug 23]. Available from: http://arxiv.org/abs/2503.02876

[36] Nechaev D, Pchelnikov A, Ivanova E. HISTAI: An Open-Source, Large-Scale Whole Slide Image Dataset for Computational Pathology [Internet]. arXiv; 2025 [cited 2025 Aug 23]. Available from: http://arxiv.org/abs/2505.12120

[37] Talo M. Automated classification of histopathology images using transfer learning. Artif Intell Med. 2019;101:101743.

[38] Giardini F, Lazzeri E, Vitale G, Ferrantini C, Costantini I, Pavone FS, Poggesi C, Bocchi L, Sacconi L. Quantification of Myocyte Disarray in Human Cardiac Tissue. Front Physiol. 2021;12:750364.

[39] Morovati B, Lashgari R, Hajihasani M, Shabani H. Reduced Deep Convolutional Activation Features (R-DeCAF) in Histopathology Images to Improve the Classification Performance for Breast Cancer Diagnosis. J Digit Imaging. 2023.

[40] Qaiser T, Rajpoot NM. Learning where to see: a novel attention model for automated immunohistochemical scoring. IEEE Trans Med Imaging. 2019;38(11):2620–2631. doi:10.1109/TMI.2019.2907049

[41] Broad A, Wright AI, de Kamps M, Treanor D. Attention-guided sampling for colorectal cancer analysis with digital pathology. J Pathol Inform. 2022;13:100110. doi:10.1016/j.jpi.2022.100110

[42] Raza M, Awan R, Bashir RMS, Qaiser T, Rajpoot NM. Dual attention model with reinforcement learning for classification of histology whole-slide images. Comput Med Imaging Graph. 2024;118:102466. doi:10.1016/j.compmedimag.2024.102466

[43] Dimitriou N, Arandjelovi¢ O, Harrison DJ. Magnifying networks for histopathological images with billions of pixels. Diagnostics (Basel). 2024;14(5):524. doi:10.3390/diagnostics14050524

[44] Otsu N. A Threshold Selection Method from Gray-Level Histograms. IEEE Trans Syst Man Cybern. 1979;9(1):62–66.

[45] K.H. Zou, S.K. Warfield, A. Bharatha, C.M.C. Tempany, M.R. Kaus, S.J. Haker, W.M. Wells, F.A. Jolesz, R. Kikinis, Statistical validation of image segmentation quality based on a spatial overlap index, Acad. Radiol. 11 (2004) 178–189, 10.1016/S1076-6332(03)00671-8.

[46] S. Ren, K. He, R. Girshick, J. Sun, Faster R-CNN: towards real-time object detection with region proposal networks, IEEE Trans. Pattern Anal. Mach. Intellect. 39 (2017) 1137–1149, 10.1109/TPAMI.2016.2577031.

[47] K. He, X. Zhang, S. Ren, J. Sun, Deep residual learning for image recognition, in: 2016 IEEE Conf. Comput. Vis. Pattern Recognit., 2016, pp. 770–778, 10.1109/CVPR.2016.90.

[48] Lin TY, Dollár P, Girshick R, He K, Hariharan B, Belongie S. Feature Pyramid Networks for Object Detection. In: 2017 IEEE Conference on Computer Vision and Pattern Recognition (CVPR). 2017. p. 2117 2125.

